# Polarized reticular states define human bone marrow stromal cell organization across homeostasis and remodeling

**DOI:** 10.64898/2026.12.28.777101

**Authors:** C. Bataclan, W. Liu, B. von der Weid, S. Ferreira Lopes, R. Sarkis, F. Schyrr, J. Sordet-Dessimoz, E. Boeri, M. Constanza, O. Spertini, S. Blum, L. de Leval, S. Cherix, B. Deplancke, O. Naveiras

## Abstract

Bone marrow (BM) mesenchymal stromal cells (MSCs) regulate hematopoiesis, yet their *in vivo* heterogeneity and functional organization in humans remain incompletely resolved. We performed single-cell RNA sequencing of lineage-negative BM cells from control (n=5) and disease-remodeled (n=3) femoral heads, generating a high-resolution atlas of 27,418 cells, including 5,885 non-hematopoietic stromal cells. CXCL12-abundant reticular (CAR) cells stratify into three transcriptionally distinct states with distinct functional signatures: a TNS3+ state enriched for hematopoietic stem and progenitor cell-supportive programs; an EGR1+ state associated with stress-response and lymphoid-supportive programs; and a SPON1+ state exhibiting progenitor-like features and multilineage differentiation priming, positioned by trajectory inference as a convergent intermediate linking fibroblastic and osteolineage MSCs to the other CAR states. Cross-dataset integration supports the conservation of these stromal states across anatomical sites, disease contexts, and experimental platforms, providing a unified framework and nomenclature for human BM stromal identity. However, stromal cells exhibit transcriptional convergence upon *in vitro* expansion, which was partially mitigated by prospective isolation and separate culture of distinct subpopulations. RNA *in situ* hybridization confirms the presence of TNS3+ and EGR1+ CAR states, while analysis of clinical samples reveals remodeling-associated changes and links stromal expression of the SPON1+ CAR-associated marker CD90 during hematopoietic recovery to subsequent acute myeloid leukemia (AML) relapse. Together, this study delineates human BM stromal heterogeneity, putative functional specialization, and transcriptional plasticity across homeostasis and remodeling, informing future mechanistic investigations and niche-directed therapeutic strategies.

**KEY POINTS:** • Three transcriptionally polarized CAR states define human BM reticular organization and are conserved across integrated datasets

• Human BM stromal remodeling accompanies hematological disease, with stromal CD90 expression during recovery associated with AML relapse

## INTRODUCTION

The human bone marrow (BM) comprises of diverse cell types that collectively regulate hematopoiesis. BM mesenchymal stromal cells (BM-MSCs) are key niche components, supporting hematopoiesis through structural and paracrine functions. CXCL12-abundant reticular (CAR) cells^1–6^ are a major BM-MSC subset residing in perivascular regions and producing high levels of the CXCL12 chemokine, essential for hematopoietic stem cell (HSC) homing, retention, and long-term maintenance^7–9^. BM-MSCs, osteoblasts, and BM adipocytes dynamically respond to inflammation or injury by modulating cytokine and growth factor secretion, thereby influencing hematopoietic recovery or contributing to myelodysplasia and leukemia^10–17^.

The International Society for Cell and Gene Therapy (ISCT) defines culture-expanded MSCs by CD90, CD73, and CD105 expression; plastic adherence; and trilineage differentiation capacity^18–23^. However, these criteria do not capture *in vivo* heterogeneity, as no single definitive *in vivo* human BM-MSC marker exists and commonly used surface antigens (CD271, CD146, STRO-1, LEPR, PDGFRα)^19,20,24–27^ likely identify overlapping but distinct stromal subsets. While single-cell RNA sequencing (scRNA-seq) has been pivotal in defining murine BM-MSC subsets and their niche organization^10,28–32^, equivalent resolution has not yet been achieved in humans. Studies of culture-expanded MSCs are confounded by selection and culture-induced drift toward convergent transcriptional profiles^33,34^. Profiling freshly isolated cells avoids these artifacts but remain subject to sampling biases. Surface marker-based enrichment risks overlooking populations not captured by the selected panels^11,35^, while BM aspirates undersample endosteal and trabecular regions, missing spatially distinct MSC subsets^36–41^. These limitations have hindered the establishment of a unified reference for human BM-MSCs *in vivo*. Although recent studies^42–44^ advanced the field by combining scRNA-seq with *in situ* profiling, stromal responses to disease remain incompletely characterized.

Here, we present a single-cell atlas of human BM-MSCs from femoral heads across homeostatic and disease-remodeled marrow, resolving transcriptionally distinct CAR, osteolineage, and fibroblastic stromal populations. We characterize CAR polarization, infer lineage relationships, and examine their alterations during disease-associated remodeling. Cross-dataset integration with published cohorts^11,36,42,45^, identifies conserved stromal populations, while the prospective isolation and culture expansion assess the retention of native transcriptional and functional features. Finally, we examine CAR spatial organization by RNA *in situ* hybridization and explore the potential clinical relevance to stromal remodeling in longitudinal BM biopsies from AML patients. This work provides a unified reference framework for human BM stromal organization, remodeling and transcriptional plasticity, establishing a foundation for exploiting discrete stromal niches in mechanistic and therapeutic contexts.

## METHODS

### Patient recruitment and sample collection

Femoral heads were obtained from patients undergoing elective total hip replacement at the Centre Hospitalier Universitaire Vaudois (CHUV; CER-VD 2017-00846). Trabecular bone fragments from epiphyseal and metaphyseal regions were collected in PBS-EDTA (1mM), with a subset fixed overnight in 4% PFA for histology.

### Multiplex Immunofluorescence

Multiplex immunofluorescence was performed on 4μm paraffin sections using the Ventana Discovery ULTRA platform (Roche Diagnostics), with sequential HRP-mediated tyramide signal amplification, heat-mediated antibody stripping, and DAPI counterstaining.

### Cell isolation and enrichment

Femoral head bone fragments were crushed and flushed with PBS-EDTA until white. Mononuclear cells were isolated by Ficoll-Paque gradient separation, followed by RBC lysis and immunomagnetic depletion of CD45⁺ and CD235a⁺ cells (Miltenyi). For subpopulation isolation, enriched cells were further stained and sorted on a BD FACSAria into PDPN⁺, CD56⁺, PDPN⁻CD56⁻CD271⁺CD90⁺, and PDPN⁻CD56⁻CD271⁺CD90⁻ populations using FMO-based gating.

### Single-cell RNA sequencing

Freshly enriched cells were stained with anti-CD45, anti-CD235a, anti-CD90, anti-CD105, Calcein-AM, and DAPI, and live non-hematopoietic cells (Calcein⁺/DAPI⁻/CD45⁻/CD235a⁻) were sorted using a BD FACSAria. Passage-2 BM-MSCs from four sorted subpopulations were trypsinized, CellPlex-multiplexed, and pooled at equal ratios. Both workflows used the 10x Genomics Chromium Single Cell 3′ v3.1 kit (Chip G), with libraries sequenced on a NovaSeq 6000.

### Bioinformatic analysis

Count matrices generated with Cell Ranger were processed in Seurat^46^ retaining cells with 1500 unique genes and <15% mitochondrial content. Datasets were SCTransform-normalized, RPCA-integrated, and clustered using shared nearest neighbor graphs. Cell–cell communication and trajectories were inferred using CellChat^47^ , and scVelo^48^ , respectively. Transcriptional programs and regulatory networks were characterized using GSEA and SCENIC^49^. Cross-dataset integration was performed using CONCORD^50^.

Detailed multiplex immunofluorescence, flow cytometry, culture, RNAscope, immunohistochemistry, and bioinformatic protocols are provided in *Supplementary Methods*.

## RESULTS

### A high-resolution single-cell transcriptomic map of BM stromal diversity and remodeling

Because human BM-MSCs lack a single defining surface antigen, we performed multiplex immunofluorescence on BM trephine biopsies to assess canonical marker distribution. CD146, CD271, CXCL12, CD90, CD73, and CD105 labeled spatially and phenotypically distinct stromal subsets with limited co-expression (**Fig.1A, SFig.1A)**, and flow cytometry confirmed that the CD271⁺ compartment extends beyond the classical ISCT immunophenotype (**SFig.1B**). This heterogeneity motivated a transcriptomic approach without positive stromal marker selection to resolve BM-MSC diversity.

**Figure 1.**
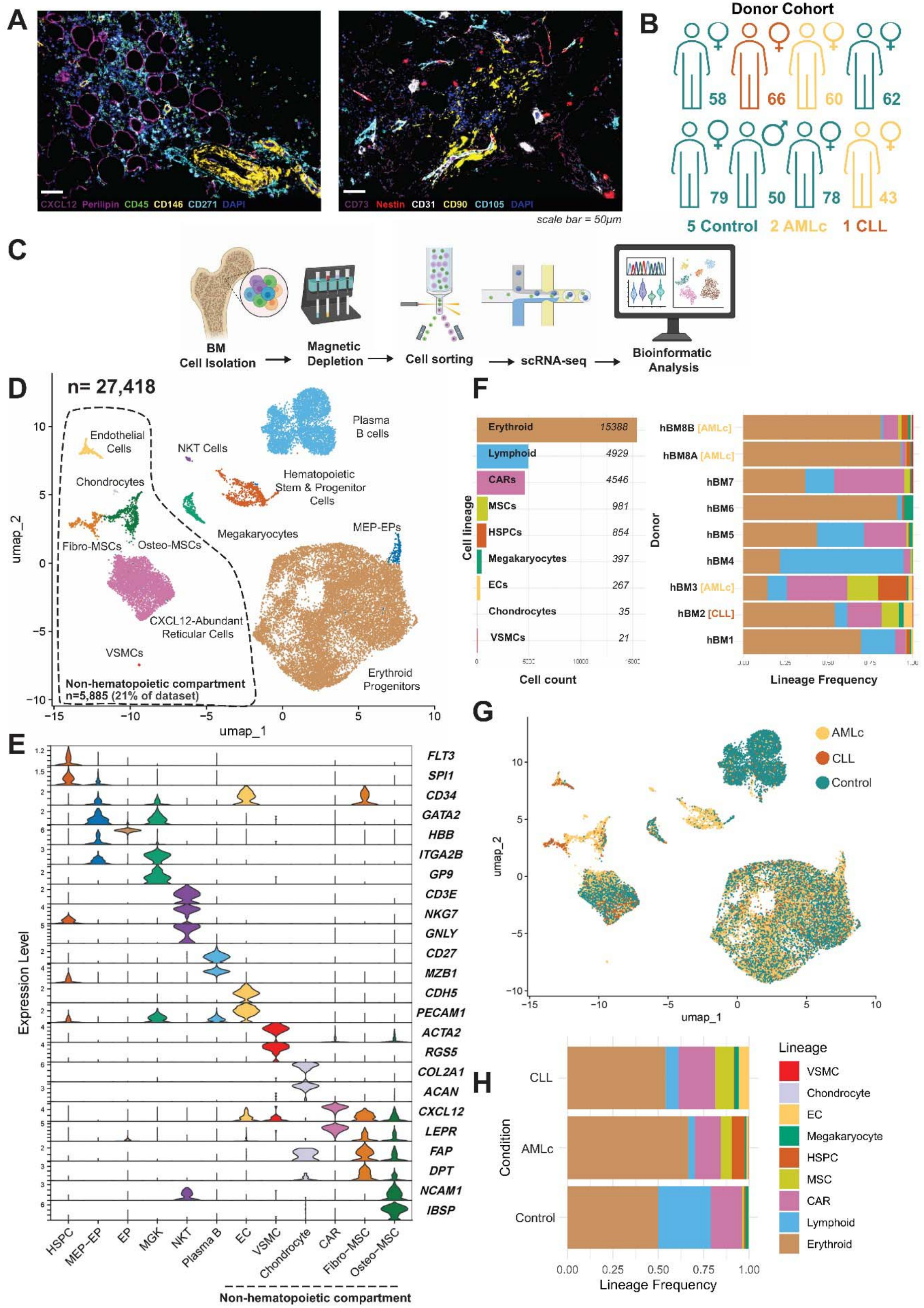
Single-cell transcriptomic profiling of the lineage-negative (CD45-CD235-) bone marrow niche in human health and disease. **(A)** Representative multiplex immunofluorescence of control human femoral head BM, using two five-marker panels. Left: CD45 (green), perilipin-1 (red), CD146 (yellow), CXCL12 (pink), and CD271 (cyan). Right: CD31 (white), nestin (red), CD90 (yellow), CD73 (pink), and CD105 (cyan). Images illustrate BM-MSC heterogeneity and partial co-expression of reported BM-MSC markers *in situ*. Scale bar, 50 μm. **(B)** Donor cohort composition, comprising aged controls and donors with remodeled marrow states: low-grade chronic lymphocytic leukemia (CLL) and acute myeloid leukemia in complete remission (AMLc). **(C)** Workflow for enrichment of lineage-negative (CD45⁻CD235a⁻) mononuclear cells from human femoral head trabecular bone. Mononuclear cells were isolated by density gradient centrifugation flowing mechanical flushing of bone fragments. Hematopoietic (CD45⁺) and erythroid (CD235a⁺) cells were depleted by sequential immunomagnetic separation, with purity confirmed by flow cytometry. Viable cells were sorted and processed for single-cell RNA sequencing using the 10x Genomic Chromium 3’ platform **(D)** UMAP embedding of 27,418 bone marrow cells resolved into 12 transcriptionally distinct clusters. The hematopoietic compartment comprises hematopoietic stem and progenitor cells (HSPC), megakaryocyte–erythroid progenitors transitioning to erythroid progenitors (MEP-EP), erythroid progenitors (EP), megakaryocytes (MGK), natural killer T cells (NKT), and plasma cells. The non-hematopoietic compartment comprises endothelial cells (ECs), vascular smooth muscle cells (VSMCs), chondrocytes, CXCL12-abundant reticular cells (CARs), fibroblastic mesenchymal stromal cells (Fibro-MSCs), and osteolineage MSCs (Osteo-MSCs). **(E)** Violin plots showing expression of representative marker genes across annotated cell populations. **(F)** Bar charts showing total cell counts and relative lineage frequencies per donor. **(G)** UMAP embedding colored by donor condition (aged control, CLL, AMLc). **(H)** Cell counts and relative lineage frequencies stratified by donor condition. NKT and plasma B cells were grouped as lymphoid; MEP-EP and EP as erythroid; Fibro-MSC and Osteo-MSC as MSC.

To capture shared and context-associated stromal populations, we sampled BM from eight individuals (**Fig.1B, S.Table 1**), aged 48–79 years (median: 61), including three with remodeled marrow: two in remission from acute myeloid leukemia (AMLc) after induction therapy and allogeneic transplantation, and one with active, low-grade chronic lymphocytic leukemia (CLL). Mechanical dissociation of femoral head trabecular bone was followed by sequential depletion of CD45⁺ and CD235a⁺ cells and flow cytometric enrichment for viable non-hematopoietic BM cells (**SFig.1C-D**) prior to 3′-scRNA-seq (10x Genomics) (**Fig.1C**). After quality control, we obtained 27,418 single-cell transcriptomes (**Fig.1D**) with high transcriptional coverage (median 26,807 UMIs; 3,953 genes per cell) and low mitochondrial content (median 4%) (**SFig.1E-F**). Data were integrated to mitigate batch effects while preserving inter-donor variability (**SFig.1G**).

Unsupervised clustering identified 12 major cell types (**Fig.1E**), including hematopoietic populations (hematopoietic stem and progenitor cells [HSPCs], megakaryocyte-erythroid progenitors [MEPs], erythroid progenitors [EPs], plasma cells, NKT cells, and megakaryocytes); vascular and skeletal populations (endothelial cells, vascular smooth muscle cells [VSMCs], and chondrocytes); and three principal mesenchymal compartments: CXCL12-abundant reticular (CAR) cells, fibroblastic MSCs (Fibro-MSCs), and osteolineage MSCs (Osteo-MSCs). Cycling cells were most frequent within HSPC, megakaryocytic, and erythroid clusters (**SFig.1H**). The non-hematopoietic stromal compartment comprised 5,885 cells, enabling dissection of mesenchymal heterogeneity.

Cell-type composition varied markedly across donors (**Fig.1F**). Compared with controls, CLL and AMLc samples showed higher frequencies of Fibro-MSCs, Osteo-MSCs, and endothelial cells, accompanied by a lower proportion of plasma cells. AMLc samples also showed elevated VSMC and HSPC frequencies (**Fig.1G-H**). These data establish a high-resolution atlas of the human BM niche that captures stromal diversity and potential remodeling-associated compositional shifts.

### Transcriptional polarization defines three distinct human CAR cell states

We next focused on the non-hematopoietic compartment, in which hematopoietic-supportive CARs^2,3,6^ formed the largest MSC population. We subsetted 4,546 CAR cells defined by near-universal expression of *CXCL12* and *LEPR* **(SFig.2A)**, both canonical CAR markers in both mouse and human BM^1–3,6,7^. Unsupervised clustering resolved three CAR subsets defined by dominant transcriptional signatures: TNS3+, EGR1+, and SPON1+ CARs (**Fig.2A-C**).

**Figure 2.**
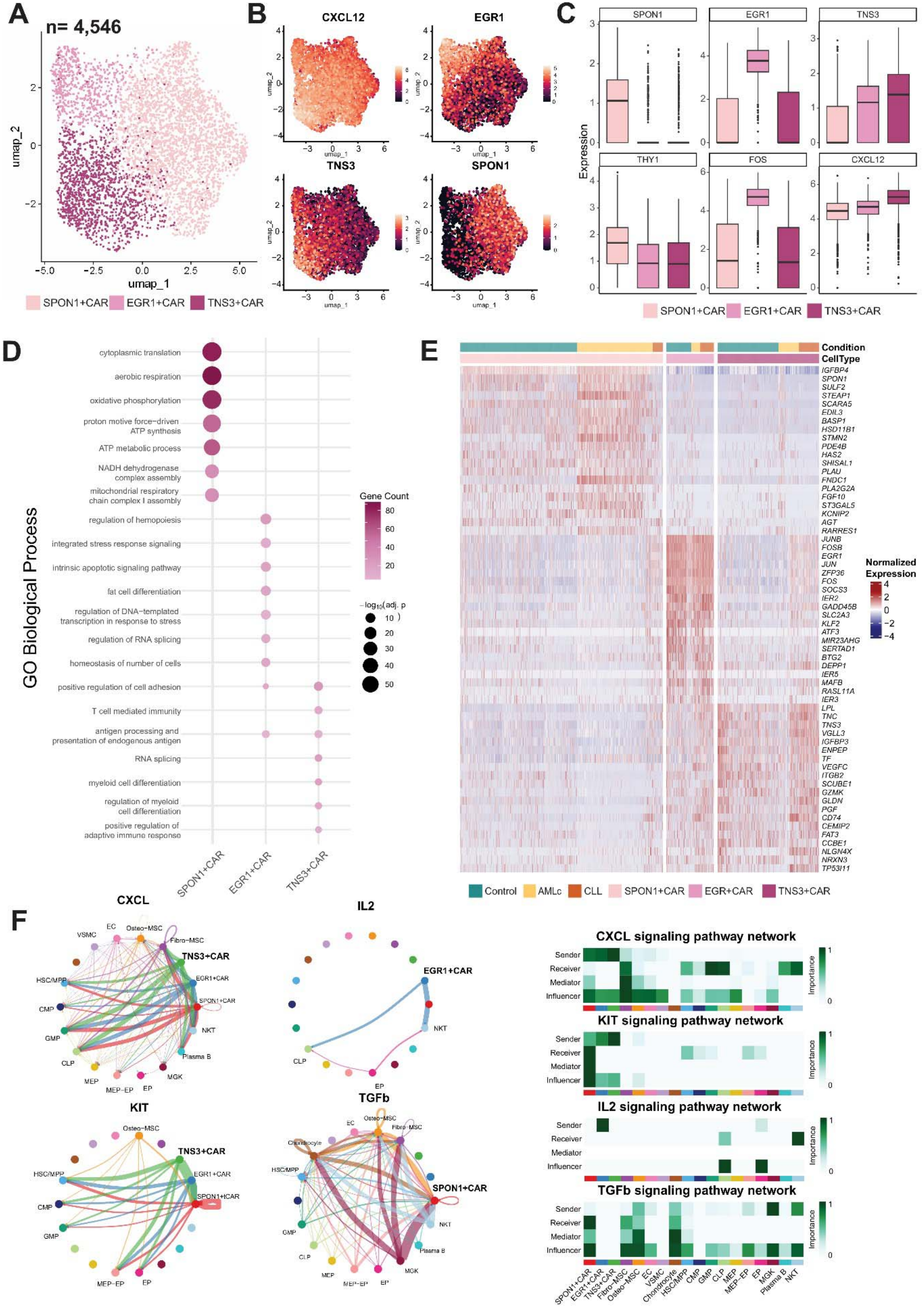
CXCL12-abundant reticular cells resolve into three transcriptionally polarized subpopulations with distinct predicted signaling roles. (A, **B)** UMAP embeddings of CAR cells (n = 4,546) colored by cluster identity (A) or normalized expression of representative stat-associated markers (*SPON1*, *EGR1*, *TNS3*) (B). (C) Box plots showing normalized expression of *TNS3*, *EGR1*, *SPON1*, *THY1*, *FOS*, and *CXCL12* across the three CAR subpopulations defined in (A). Boxes span the first to third quartile; center lines denote the median; whiskers extend to the most extreme values within 1.5× the interquartile range. (D) Dot plot of the top seven significantly enriched Gene Ontology (GO) biological process terms in each CAR state. adj. *P*, Benjamini–Hochberg-corrected *P*-value. (E) Heatmap of normalized, gene-wise Z-score-scaled expression of the top significantly upregulated genes for each CAR state. Top color bars indicate cluster identity and donor condition. (F) Chord diagrams of significant ligand–receptor interactions predicted by CellChat, with line thickness proportional to interaction probability and arrows indicating signaling directionality from source to target. Accompanying heatmaps show the predicted signaling role of each cell population, with color intensity reflecting CellChat centrality scores quantifying each group’s importance as a sender, receiver, or mediator of intercellular communication.

TNS3+ CARs exhibit the highest *CXCL12* expression among all CARs (**Fig.2C**). They are enriched for hematopoietic niche-supportive programs, including regulation of myeloid cell differentiation and adaptive immunity (**Fig.2D**).

EGR1+ CARs express immediate-early response genes (*EGR1, JUN, FOS*) and immunomodulatory factors (*ZFP36, KLF2, IRF1*) (**Fig.2C, SFig.2B**), consistent with a stress-responsive stromal state^51–54^. Pathway enrichment further highlighted apoptotic signaling and the unfolded protein response (**Fig.2D**). Unlike multiple myeloma (MM)-associated inflammatory CARs^36^, they lack comparable enrichment of key inflammatory markers such as *IL6* and *LIF* (**SFig.2A**), suggesting a putative identity as an immunomodulatory state rather than a disease-specific inflammatory phenotype.

SPON1+ CARs, the largest subpopulation (∼60%), express matrix-remodeling genes and elevated levels of *THY1* (**Fig.2C**). Cross-dataset comparison (**SFig.3A-D**) reveals transcriptional concordance with the previously described THY1^+^ MSC population^42^ (**Fig.2C**). Enrichment of oxidative phosphorylation and ATP synthesis programs (**Fig.2D**) suggests a metabolically active state with potential progenitor-like properties and stromal plasticity. Higher-resolution clustering of SPON1+ CARs identifies an adipogenic marker-expressing subpopulation (**SFig.2C-D**), suggestive of lineage priming. However, markers used to define "Adipo-CARs", such as *LPL* and *CEBPA*^29–31,42^, were broadly expressed across CAR subsets, limiting their specificity. SPON1+ CARs also exhibited the highest levels of *IGFBP2* and *IGFBP4* (**SFig.2E**), regulators of adipogenesis^55,56^, suggesting intrinsic regulation of adipogenic commitment.

**Figure 3.**
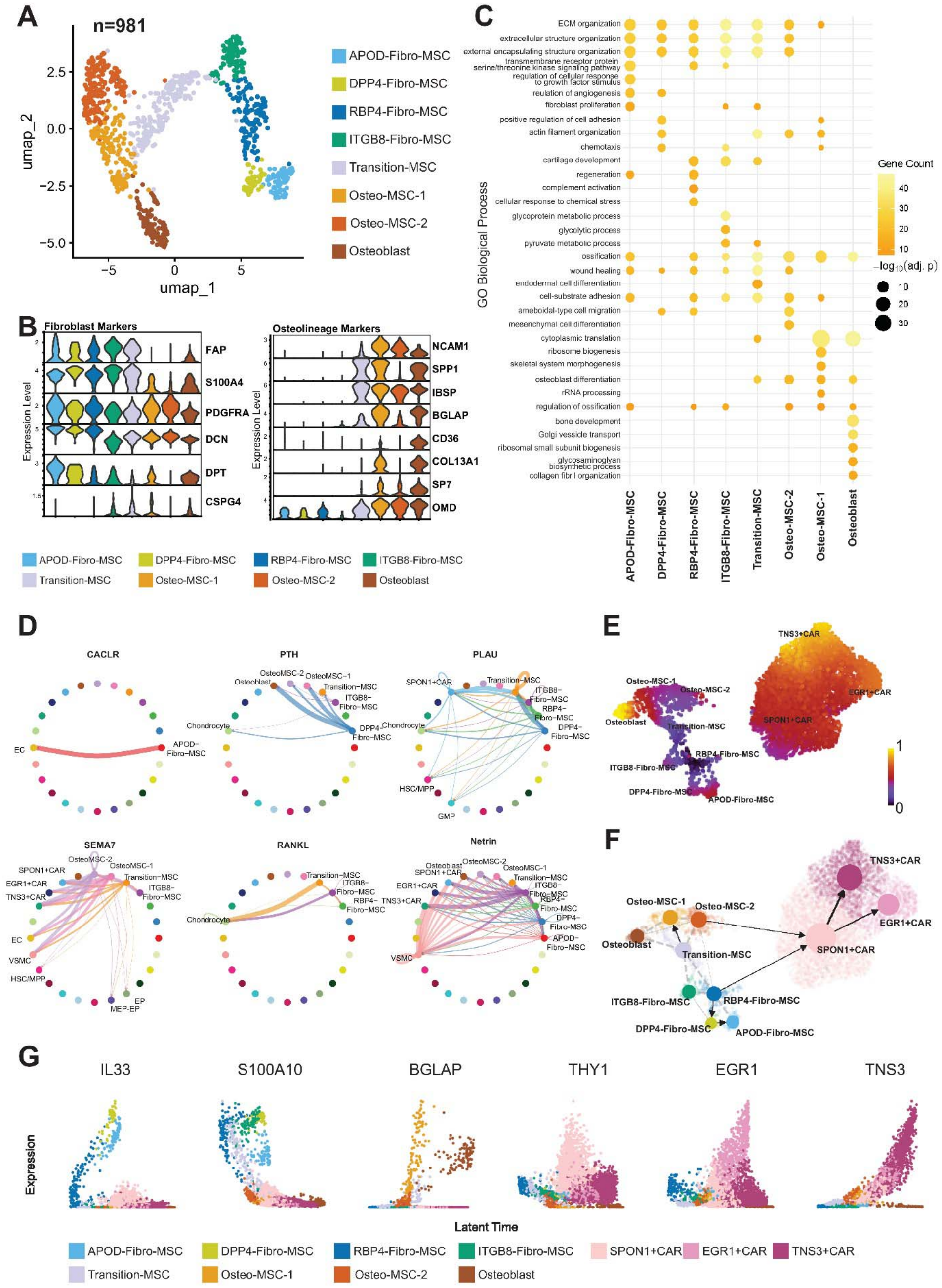
Transcriptional continuity and inferred lineage relationships reveal a putative convergent stromal hierarchy. **(A)** UMAP embedding of non-CAR MSC cells (n = 981) resolved into eight subclusters: APOD-Fibro-MSC, Chondro-MSC, DPP4-Fibro-MSC, ITGB8-Fibro-MSC, Osteo-MSC, osteoblasts, RBP4-Fibro-MSC, and Transition-MSC. **(B)** Violin plots of normalized expression of general fibroblastic and osteolineage markers alongside cluster-specific markers for populations defined in (A). **(C)** Dot plot of the top seven significantly enriched Gene Ontology (GO) biological process terms for each MSC subpopulation. **(D)** Chord diagrams of significant ligand–receptor interactions predicted by CellChat, with line thickness proportional to interaction probability and arrows indicating signaling directionality from source to target. **(E)** UMAP embedding of MSC and CAR cells colored by latent time imputed from transcriptional dynamics using RNA velocity. **(F)** Partition-based graph abstraction (PAGA) of inferred directional transitions among MSC and CAR subpopulations, overlaid on a UMAP embedding. Node size is proportional to cell number, edge thickness reflects connectivity confidence, and arrows denote the predicted direction of cell state transitions. Dashed edges indicate low-confidence connections. **(G)** Expression dynamics of selected marker genes across MSC and CAR cells ordered by latent time (early to late, left to right). Expression values represent the sum of spliced and unspliced transcripts. Cells are colored by cluster.

Examination of human orthologs of spatially resolved murine genes^57^ suggested differential niche compartmentalization: TNS3+ CARs were enriched for canonical niche factors, SPON1+ CARs for endothelial markers, and EGR1+ CARs for pericyte-associated programs (**SFig.2F**).

CAR state composition and transcriptional programsalso exhibited condition-associated shifts in remodeled BM. SPON1+ CARs showed increased relative abundance and expression of remodeling-associated genes in AMLc samples, whereas EGR1+ CAR-associated programs were elevated across all CAR clusters in the CLL sample (**Fig.2E**). These observations remain exploratory given the limited cohort size.

Despite biological variability in CAR state abundance (**SFig.4A**), donor-adjusted pseudobulk differential expression retained state-specific signatures (**SFig.4B-C**). CAR state explained more transcriptional variance than donor identity among state-defining genes (**SFig.4D**), and leave-one-donor-out analyses demonstrated strong concordance of differential expression estimates (**SFig.4E**), supporting the robustness of CAR transcriptional polarization.

**Figure 4.**
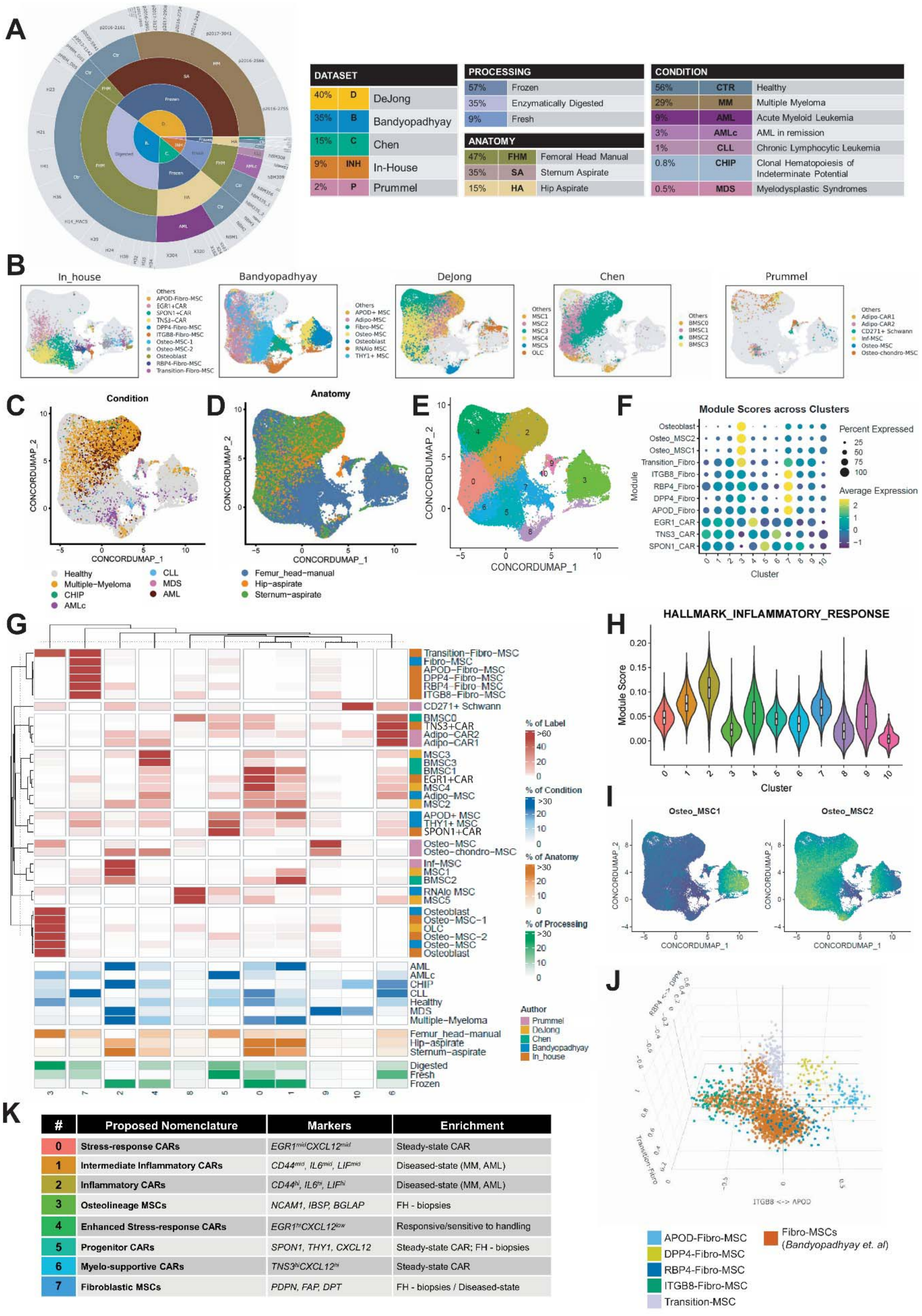
Cross-dataset integration reveals conserved stromal states and supports a unified CAR and MSC nomenclature. **(A)** Composition of the integrated dataset generated using CONCORD, comprising 61,499 cells across five datasets (De Jong et al., Bandyopadhyay et al., Chen et al., Prümmel et al., and our in-house cohort). Datasets span distinct tissue processing methods (fresh, enzymatically digested, cryopreserved), anatomical sources (sternal aspirate, iliac crest aspirate, femoral head trabecular bone), and disease conditions (healthy, multiple myeloma, AML, AML in complete remission, CLL, clonal hematopoiesis of indeterminate potential [CHIP], and myelodysplastic syndromes [MDS]). **(B)** UMAP projections of individual source datasets within the integrated embedding, colored by original dataset annotations. **(C-E)** UMAP plots of the integrated dataset colored by disease condition, anatomical source, and cluster. **(F)** Enrichment of transcriptional modules derived from in-house stromal populations across clusters. **(G)** Heatmap showing the distribution of source annotations (**up**), disease conditions (**middle**), and tissue processing methods (**bottom**) across clusters in the integrated dataset. Values represent the proportion of cells from each annotation, disease condition, or processing method in each cluster, relative to the total number of cells within that annotation, condition, or processing category. **(H)** Module scores for the Hallmark Inflammatory Response gene set across integrated clusters. **(I)** Cell level module scores for for Osteo-MSC1 and Osteo-MSC2 signatures, derived from in-house annotations, projected onto the integrated dataset. **(J)** 3D scatter plot of fibroblastic transcriptional modules scores comparing in-house Fibro-MSC subpopulations with Fibro-MSCs from Bandyopadhyay et. al. Axes represent differences between paired module scores (*ITGB8-APOD* and *RBP4 – DPP4)* and the Transition – MSC module score. Individual cells are colored by their original population identity. **(K)** Proposed unified nomenclature, conserved marker signatures, and enrichment across the integrated dataset for CAR and MSC subpopulations.

To examine the regulatory basis of CAR transcriptional polarization, we performed gene regulatory network inference using SCENIC^49^ (**SFig.5A**), identifying distinct motif-supported regulons across CAR states, including *HLF* and *EPAS1* in TNS3+ CARs, *EGR1* and *NR4A1* in EGR1+ CARs, and *CEBPA* and *FOXD1* in SPON1+ CARs (**SFig.5B**).

**Figure 5.**
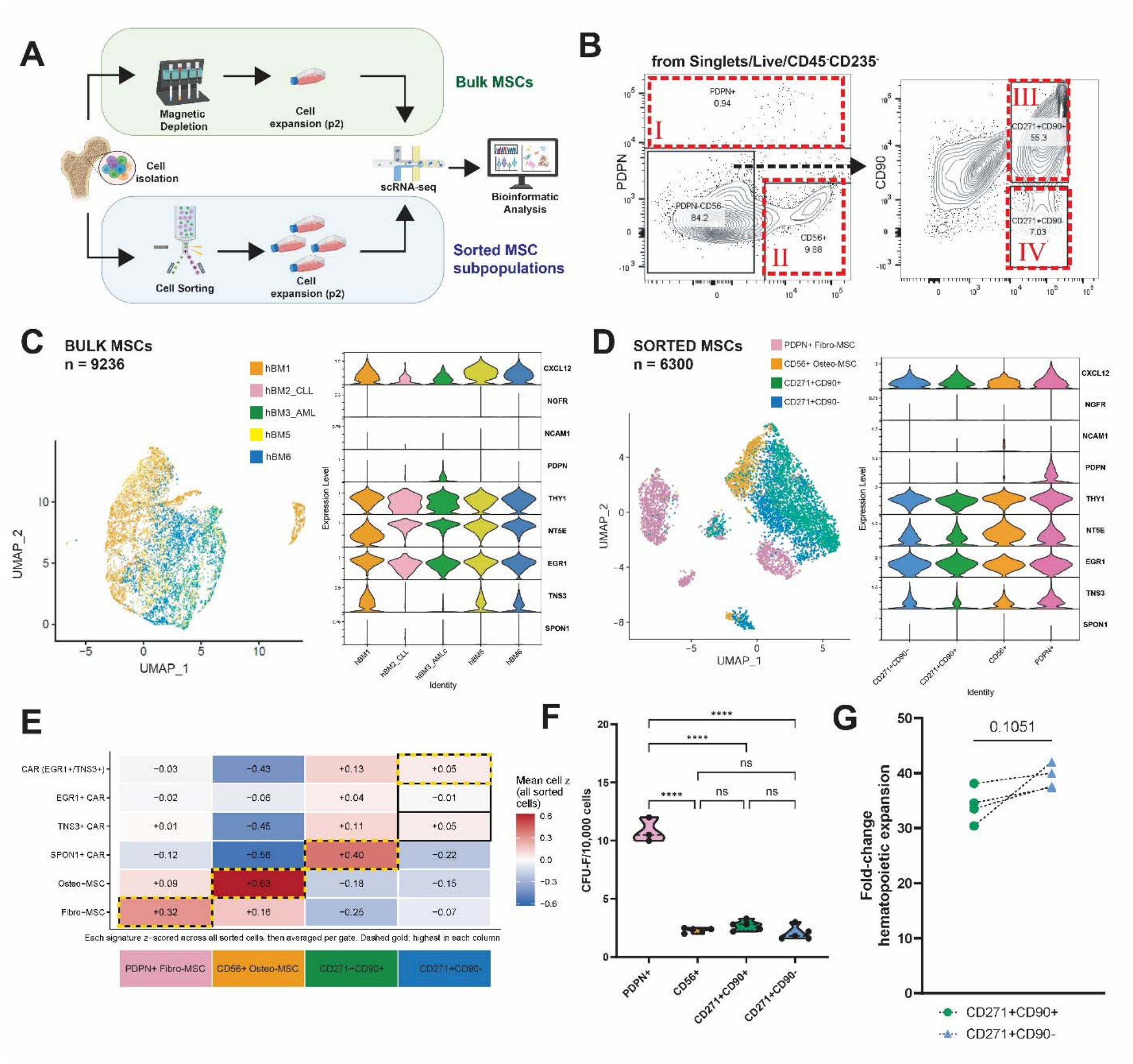
Culture-associated transcriptional convergence and partial retention of native stromal identities following prospective isolation. **(A)** Schematic of the experimental workflow for bulk and prospectively isolated BM-MSCs expanded *in vitro*. Mononuclear cells were isolated from mechanically flushed human femoral head trabecular marrow by density gradient centrifugation. For bulk MSC cultures (top), CD45⁺ and CD235a⁺ were magnetically depleted, followed by selection of plastic-adherent cells. For prospectively isolated MSC cultures (bottom), cells were sorted into four stromal fractions: PDPN⁺ (Fibro-MSC-enriched), CD56⁺ (Osteo-MSC-enriched), CD271⁺CD90⁺ (SPON1+ CAR-enriched), and CD271⁺CD90⁻ (EGR1+ and TNS3+ CAR-enriched), and expanded independently. Both workflows involved expansion to passage 2 (P2), followed by scRNA-seq using the 10x Genomics Chromium 3′ platform with CellPlex sample multiplexing. (B) Representative flow cytometry contour plots illustrating the gating strategy for prospective isolation of the four stromal fractions. (C) UMAP embedding of 9,236 culture-expanded bulk MSCs from five donors, colored by donor identity, alongside violin plots showing normalized expression of representative native stromal markers. (D) UMAP embedding of 6,300 culture-expanded MSCs derived from prospectively isolated populations from a single control donor, colored by original sorting identity, alongside violin plots showing normalized expression of representative native stromal markers across sorted fractions. **(E)** Heatmap showing enrichment of native stromal transcriptional signatures across separately expanded stromal fractions. Signatures were refined by excluding immediate-early response and leukocyte-associated genes. Values represent cell-level module scores Z-score-normalized across all sorted cells and subsequently averaged within each sorted fraction. Dashed gold outlines indicate the highest mean signature score within each fraction. **(F)** Colony-forming unit-fibroblast (CFU-F) frequency across prospectively isolated stromal fractions, expressed as the number of colonies per 10,000 input cells. Individual points represent experimental replicates. ****, P < 0.0001; ns, not significant. **(G)** Hematopoietic expansion in co-cultures of human CD34⁺ hematopoietic cells with CD271⁺CD90⁺- or CD271⁺CD90⁻-derived MSCs, expressed as the fold-change in CD45⁺ hematopoietic cell number. Connected points indicate matched experimental replicates (n = 4 per condition; two-sided paired t test, P = 0.1051).

*EBF1* and *PPARG* regulon activities were preferentially associated with CAR cells, despite broader *EBF1* expression across MSC subsets. *FOXC1* and *EBF3*, established regulators of murine CAR identity and hematopoietic niche maintenance^58,59^, were expressed across all three CAR states but did not yield detectable motif-supported regulons for within-CAR analysis (**SFig.5C-E**).

To investigate functional differences in niche support, we used CellChat^47^ to infer ligand-receptor interactions between CAR subsets, other stromal cells, and hematopoietic progenitors resolved into HSC/MPPs, CMPs, MEPs, GMPs, and CLPs (**SFig.2G-H)**. Canonical CAR-HSPC interactions, including *CXCL12-CXCR4*, *KITLG-KIT, ANGPT1-TEK*, *OSM*, and *VCAM1* signaling, were broadly predicted across CAR states (**Fig.2F**, **SFig.2I**), indicating shared hematopoietic support programs. TNS3+ CARs showed the strongest predicted interactions with HSPCs, consistent with their high *CXCL12* expression and niche-supportive profile^7,60^. EGR1+ CARs showed preferential predicted interactions with lymphoid populations, including NKT cells and CLPs, via the *IL7-IL7R/IL2RG* axis (**SFig.2J**), suggesting a supportive role in lymphopoiesis^61,62^. SPON1+ CARs were predicted to preferentially receive TGFβ signaling from Fibro- and Osteo-MSCs, chondrocytes, and megakaryocytes (**SFig.2I**), and co-expressed *TGFB1 and ACVR1*, consistent with remodeling and osteochondrogenic priming^63^. These predicted signaling differences further support the putative functional specialization of CAR states. Together, these data define three transcriptionally polarized CAR states with distinct regulatory programs and putative functional specializations: a hematopoietic and myeloid-d supportive TNS3+, a responsive EGR1+ with putative lymphoid -supportive properties and a progenitor-like SPON1+ state associated with stromal remodeling and multilineage priming.

### Fibroblastic and osteolineage MSCs span graded states with distinct niche programs

Beyond CARs (**Fig.2**), we resolved 981 additional BM-MSCs with low *CXCL12* and *LEPR* expression, comprising Fibro-MSCs (*FAP, DPT*) and Osteo-MSCs (*NCAM1, IBSP*) (**Fig.1E**). These cells displayed a *PDPN*⁺*CD146*⁻*CD164*⁺*CD73*⁺ transcriptomic signature associated with skeletal stem and progenitor populations initially identified in fetal tissues^64,65^, suggesting roles in skeletal maintenance and repair.

Subclustering resolved eight transcriptionally distinct subpopulations spanning a fibroblastic-to-osteolineage continuum, with intermediate populations showing mixed programs (**Fig.3A-B; SFig.6A**). Subset composition differed by condition: fibroblastic populations predominated in CLL, intermediate states in AMLc, and Osteo-MSC-1 and Osteo-MSC-2 were enriched in controls (**SFig.6B**). These exploratory observations suggest disease-associated remodeling shifts the balance between fibroblastic and osteolineage states^42,66^.

**Figure 6.**
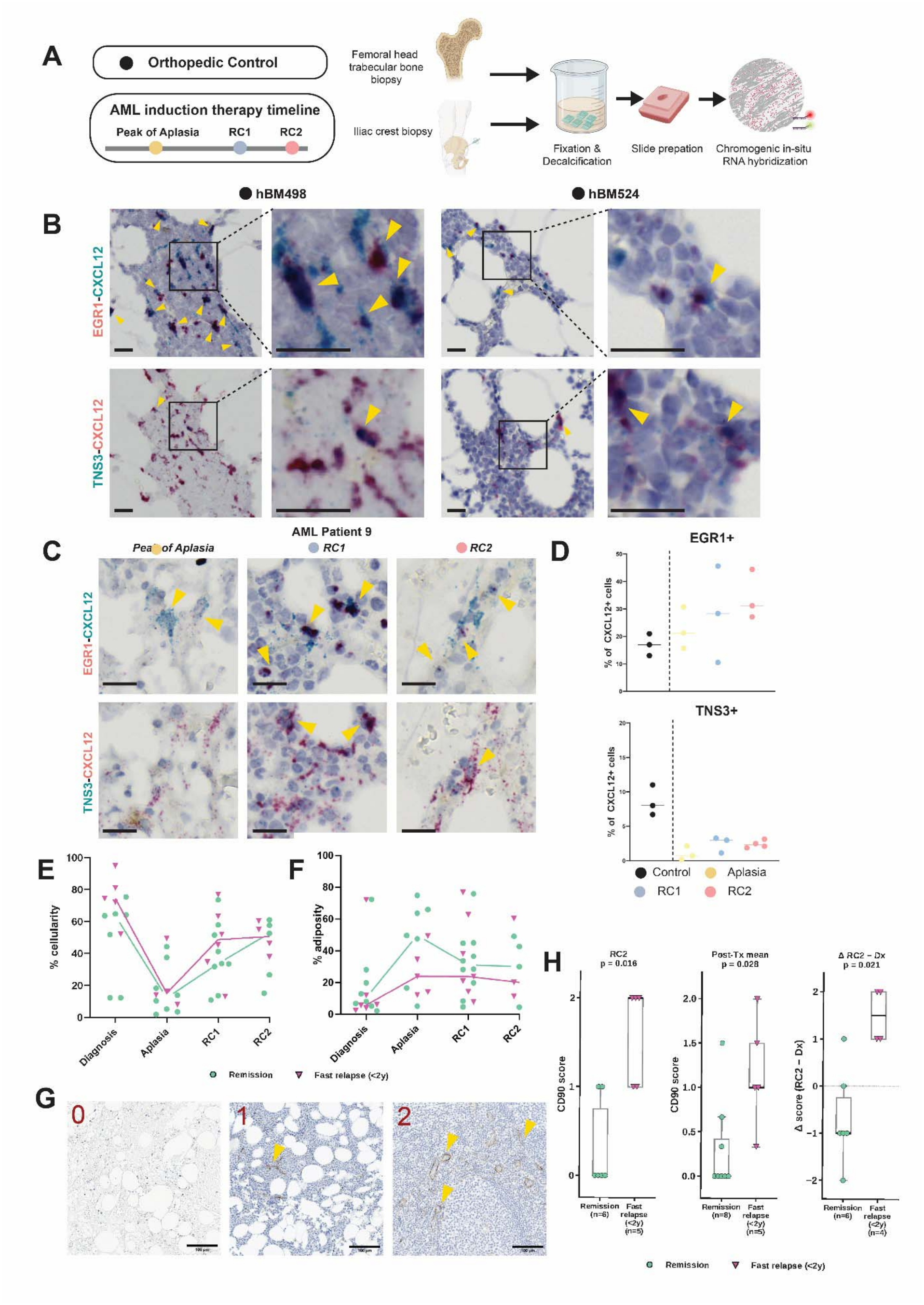
*In situ* characterization of polarized CAR states and clinical associations of stromal CD90 expression during bone marrow remodeling. (A) Schematic of the tissue processing and RNA *in situ* hybridization workflow for control femoral head trabecular bone and iliac crest trephine biopsies obtained during AML induction chemotherapy. Sampling time points include peak aplasia (∼17 days post-induction), recovery following the first induction cycle (RC1, ∼35 days after first 7+3 induction), and recovery following the second induction cycle (RC2, ∼35 days after the second induction). (B) Representative chromogenic duplex RNAscope images from two control donors showing EGR1⁺CXCL12⁺ (top) and TNS3⁺CXCL12⁺ (bottom) CAR cells in trabecular bone sections. Boxed regions are shown at higher magnification. (C) Representative chromogenic duplex RNAscope images from one AML patient showing *EGR1*⁺*CXCL12*⁺ (top) and *TNS3*⁺*CXCL12*⁺ (bottom) CAR cells at peak aplasia, RC1, and RC2. Yellow arrowheads indicate double-positive cells. Chromogenic channel assignments are indicated by the corresponding text colors. Scale bar, 50 μm. (D) Quantification of *EGR1*⁺*CXCL12*⁺ (top) and *TNS3*⁺*CXCL12*⁺ (bottom) CAR cells in control and in post-induction AML marrow, expressed as a percentage of total CXCL12⁺ cells. (E, F) Longitudinal quantification of bone marrow cellularity (E) and adiposity (F) using MarrowQuant 2.0 in a previously described AML cohort (n = 27), stratified by clinical outcome: sustained remission or early relapse within two years. Measurements are shown at diagnosis (Dx), peak aplasia, RC1, and RC2. Individual points represent patient-level measurements, with lines connecting group-level summary values across time points. (G) Representative CD90 immunohistochemistry images illustrating the semi-quantitative scoring of stromal CD90 immunoreactivity (scores 0–2). Yellow arrowheads indicate CD90⁺ stromal structures. (H) Comparison of stromal CD90 scores between patients remaining in remission and those experiencing early relapse within two years in a subset of the AML cohort. Comparisons include CD90 scores at RC2 (left; remission, n = 6; early relapse, n = 5), mean post-treatment CD90 scores (middle; remission, n = 8; early relapse, n = 5), and within-patient changes in CD90 scores between diagnosis and RC2 (right; remission, n = 6; early relapse, n = 4). Individual points represent patients. Nominal *P* values were calculated using two-sided Mann–Whitney U tests.

Pathway enrichment suggested two principal axes of functional specialization (**Fig.3C**). Osteolineage populations were transcriptionally distinct, enriched for bone development and matrix organization, with Osteo-MSC-1 additionally enriched for skeletal morphogenesis and Osteo-MSC-2 for differentiation and migration programs, suggesting lineage plasticity. Fibroblastic populations were instead associated with angiogenesis and ECM remodeling (APOD-Fibro-MSCs), cell motility (DPP4-Fibro-MSCs), multilineage differentiation (RBP4-Fibro-MSCs), and cartilage development and metabolic activity (ITGB8-Fibro-MSCs)^67–69^. Transition-MSCs displayed overlapping osteogenic and fibroblastic programs, consistent with an intermediate transcriptional identity.

Cell–cell communication analysis identified BM-MSC subsets as putative signaling hubs interacting with endothelial cells, CARs, chondrocytes, and hematopoietic populations **(Fig.3D, SFig.6C-D)**. Fibroblastic subsets were predicted to engage in signaling associated with tissue remodeling and suppression of premature differentiation^70–73^, alongside bidirectional crosstalk with CARs^74–76^.

Non-reticular BM-MSCs thus constitute a fibro-osteogenic continuum with distinct differentiation-associated programs and putative structural and signaling roles within the BM niche.

### RNA velocity predicts a convergent stromal hierarchy with a central reticular intermediate

To explore hierarchical relationships suggested by BM-MSC continuity and SPON1+ CAR progenitor-like features, we applied RNA velocity analysis (scVelo^48^). Fibroblastic and osteolineage MSCs occupied early latent states, consistent with progenitor-like identities, whereas osteoblasts and TNS3+ CARs occupied more differentiated positions along the inferred trajectories (**Fig.3E**).

Partition-based graph abstraction (PAGA) integrating RNA velocity and latent time (**Fig.3F**) predicted two potential CAR progenitor pools: Osteo-MSC-2 and RBP4-Fibro-MSCs. These inferred trajectories converged on SPON1+ CARs, which co-expressed vascular-associated and niche-remodeling programs^77–80^, and subsequently diverged into two transcriptionally polarized CAR branches: a TNS3+ CAR branch associated with hematopoietic support, and an EGR1+ CAR branch linked to stress-responsive and immunomodulatory functions (**Fig.3F-G, SFig.6E**). These findings position SPON1+ CARs as a putative central intermediate bridging progenitor-like populations and more differentiated reticular states.

RBP4-Fibro-MSCs occupied the earliest latent time, with predicted trajectories toward SPON1+CARs, fibroblastic populations (APOD- and DPP4-Fibro-MSCs), and ITGB8-Fibro-MSCs (upregulating *CRTAC1* and *PRG4*) (**Fig.3F, SFig.6E-F**), suggesting multilineage potential. Transition-MSCs showed inferred bidirectional trajectories between osteolineage and fibroblastic states, with osteolineage progression marked by sequential expression of early (*NCAM1*, *SPP1*) and mid-to-late (*OMD*, *BGLAP*) osteogenic markers (**Fig.3F, SFig.6E**). Gradual transitions between fibroblastic subsets, including increased expression of immune and ECM genes (e.g., *IL33*, *EBF2*, *MFAP5*, *F10*), further supported a transcriptional continuum rather than discrete population boundaries (**Fig.3F-G, SFig.6E**).

Predicted CAR trajectories predominantly originated from Osteo-MSC-2 in controls, whereas RBP4-Fibro-MSC-associated trajectories and intermediate states were more prominent in AMLc and CLL samples (**Fig.3F**, **SFig.6B,G**). Although exploratory given the limited cohort size, these observations suggest that the relative contribution of stromal progenitor populations to CAR polarization may vary during BM remodeling.

### Cross-dataset integration reveals conserved stromal states and supports a unified nomenclature

Although recent single-cell studies have revealed aspects of BM-MSC heterogeneity, the extent to which stromal states are conserved across datasets remains unclear due to differences in isolation protocols, anatomical sites, disease contexts, and bioinformatic configurations.

To address this, we integrated our dataset with four published BM-MSC atlases^11,36,42,45^ using CONCORD, an integration method optimized for imbalanced and heterogeneous datasets^81^, combined with a dedicated preprocessing workflow. Differences in intronic read inclusion during Cell Ranger processing (10x Genomics) emerged as a major technical confounder and were therefore included as a batch covariate (**SFig.7A**). The integrated atlas comprised 61,499 BM-MSCs across 59 batches, spanning diverse anatomical sites and clinical conditions (**Fig.4A**). Cells retained dataset-associated transcriptional features while co-localizing with similar populations across cohorts (**Fig.4B**). Anatomical and disease-associated shifts were evident, including bone-lining populations present in femoral head samples but not in aspirates, and a distinct cluster enriched for cells from MM and AML samples (**Fig.4C-D).**

Unsupervised clustering identified 11 stromal cell states (**Fig.4E**), with differential enrichment of transcriptional signatures from our dataset across the integrated clusters (**Fig.4F**). These states were represented across independent cohorts, supporting their conservation (**Fig.4G**), and included CAR states corresponding to niche-supportive and stress-responsive, and progenitor-like programs, alongside disease-associated inflammatory states largely restricted to pathological samples. Notably, stress-responsive CARs remained transcriptionally distinct from disease-associated inflammatory populations, distinguishing putative physiological niche adaptation (Cluster 4) from disease-associated inflammation (Clusters 1 and 2) (**Fig.4H**). Within stress-response and myelo-supportive CARs (Clusters 0, 4, and 6), *EGR1* was inversely correlated with *CXCL12* (ρ = -0.41, P = 0.003), a relationship absent across all CARs (**SFig.7B**).

Osteogenic populations displayed a consistent transcriptional divergence between a CAR-aligned state and one with a stronger osteolineage bias (**Fig.4I**). RBP4- and ITGB8-associated fibroblastic states were reproduced across independent datasets, with APOD- and DPP4-Fibro-MSCs predominantly represented in disease-associated samples (**Fig.4J**). Clusters with low RNA content or mixed hematopoietic-stromal signatures were excluded from downstream analysis, refining the definition of a bona fide stromal taxonomy (**SFig.7C-D**). To provide a framework for cross-study comparison, we propose a unified nomenclature for the resulting conserved states (**Fig.4K**), in which our TNS3+, EGR1+, and SPON1+ CARs correspond to Myelo-supportive, Stress-response, and Progenitor CARs, respectively.

### Culture expansion drives transcriptional convergence and partial loss of stromal cell heterogeneity

Having established a reference framework for native human BM stromal identities, we next asked whether they are retained during culture expansion. This is particularly relevant given the use of *in vitro*-expanded BM-MSCs in cell-based therapies for conditions such as refractory graft-versus-host disease^82–85^, and the challenges of predicting and standardizing their *in vivo* effects^86^.

We performed scRNA-seq on passage 2 (P2) bulk BM-MSCs from five previously profiled donors (**Fig.5A, upper panel**). For comparison, we sorted PDPN⁺ (Fibro-MSC-enriched), CD56⁺ (Osteo-MSC-enriched), CD271⁺CD90⁺ (SPON1+ CAR-enriched), and CD271⁺CD90⁻ (EGR1+/TNS3+ CAR-enriched) populations from the lineage-negative fraction of a single control donor, expanded each for two passages over three weeks, and performed scRNA-seq (**Fig.5A, lower panel; Fig.5B**). After quality control, we obtained 9,236 bulk and 6,300 prospectively isolated MSC transcriptomes (**Fig.5C-D, SFig.8A-B**). Bulk cultured MSCs showed reduced transcriptional heterogeneity compared to freshly isolated cells (**Fig.1D,2A**), with attenuated expression and specificity of native stromal markers across donors and clusters (**Fig.5C, SFig.8C-D**). Notably, *NGFR* (CD271), encoding a key surface marker for CFU-F enrichment from the BM, was poorly maintained transcriptionally (**Fig.5C-D**), suggesting culture-associated phenotypic drift. Among culture-expanded progeny, fibroblastic (PDPN⁺) cells retained substantial transcriptional segregation and gave rise to multiple distinct clusters, whereas CAR-enriched populations (CD271⁺CD90⁺ and CD271⁺CD90⁻) converged toward shared transcriptional profiles. Osteolineage-enriched cells partially overlapped with these populations while retaining limited lineage-associated features (**Fig.5D, SFig.8E-F**).

Mapping analyses revealed that convergent clusters originated from multiple initial populations, supporting partial loss of population-specific identity during expansion (SFig.8G). Neighborhood-based quantification of identity retention further showed that PDPN⁺ cells remained the most transcriptionally segregated, whereas CD271⁺CD90⁻ cells exhibited the greatest mixing (**SFig.8H**). Despite this convergence, scoring of native stromal signatures, excluding immediate-early response and leukocyte-associated genes, revealed preferential enrichment of Fibro-MSC, Osteo-MSC, and SPON1+ CAR-associated programs within PDPN⁺, CD56⁺, and CD271⁺CD90⁺ populations, respectively (AUC=0.63, 0.66, and 0.67). In contrast, CD271⁺CD90⁻ cells showed negligible enrichment for the combined TNS3+/EGR1+ CAR signature (AUC=0.52), consistent with their greater transcriptional mixing (**Fig.5E, SFig.8I**). Functionally, fibroblastic (PDPN⁺) cells displayed significantly higher colony-forming potential (Fig.5F). All culture-expanded stromal populations supported hematopoietic cell expansion relative to monoculture (SFig.8J). Notably, CD271⁺CD90⁻-derived MSCs showed a non-significant trend toward greater CD45⁺ cell expansion than their CD271⁺CD90⁺ counterparts in human CD34⁺ co-cultures (P=0.1051; Fig.5G), directionally consistent with the predicted hematopoietic-supportive properties of native TNS3+/EGR1+ CARs.

Standard plastic-adherent MSC culture thus obscures native stromal heterogeneity through transcriptional convergence, which prospective isolation of distinct populations partially mitigates. Differential retention of native transcriptional and functional features highlights the importance of cellular origin in interpreting the biological and therapeutic properties of culture-expanded MSCs.

### *In situ* characterization reveals CAR state organization and dynamics during stromal remodeling

We next examined the spatial organization and remodeling of CAR states in native human BM. We performed RNA *in situ* hybridization using *CXCL12* as a pan-reticular cell marker alongside state-associated transcripts: *TNS3* (hematopoietic-supportive), *EGR1* (stress-responsive), and *PLIN1* (adipogenic priming) (**Fig.6A, SFig.9A**). In control femoral head samples, we detected discrete *CXCL12*^+^ cells co-expressing *TNS3*, *EGR1*, or *PLIN1* (**Fig.6B; SFig.9B**). *PLIN1*⁺*CXCL12*⁺ CARs localized predominantly to adipocyte-rich (yellow marrow) regions (**SFig.9B**), whereas *TNS3*⁺*CXCL12*⁺ and *EGR1*⁺*CXCL12*⁺ CARs were broadly distributed throughout hematopoietic (red marrow) areas without apparent enrichment at vascular or endosteal surfaces, consistent with an interstitial stromal distribution. Detection of *EGR1*⁺*CXCL12*⁺ cells confirms that this state is present *in situ* and not induced by dissociation.

To assess CAR state dynamics during hematopoietic stress and recovery, we analyzed serial BM biopsies across induction chemotherapy for AML(**Fig.6C, SFig.9C**), a period when the marrow undergoes aplasia followed by progressive hematopoietic recovery^87^. CAR composition shifted in parallel: relative to controls, *EGR1*⁺*CXCL12*⁺ CARs increased from 18% to 28% of total *CXCL12^+^* cells during aplasia and regeneration, whereas *TNS3*⁺*CXCL12*⁺ CARs decreased from 8% to 3% (**Fig.6D**), suggesting a shift toward the stress-responsive CAR during hematopoietic disruption. *EGR1*⁺*CXCL12*⁺ CARs were similarly detectable in acute lymphoblastic leukemia patients with refractory cytopenia following CAR-T cell therapy (**SFig. 9D**).

SPON1+ CARs preferentially express *THY1* (CD90), and THY1^+^ MSCs and fibroblastic populations have been linked to age-associated and fibro-inflammatory remodeling^43,66^. We therefore examined whether stromal CD90 relates to clinical outcome in a previously described AML cohort^87^. MarrowQuant 2.0 quantification captured chemotherapy-induced aplasia, adipocyte expansion, and hematopoietic recovery, with comparable cellularity and adiposity trajectories in patients who remained in remission and those who relapsed within two years (**Fig.6E-F**). Against this compositional background, semi-quantitative scoring of stromal CD90 immunoreactivity in a patient subset (**Fig.6G**) revealed higher scores in relapsing patients following the second induction cycle (RC2; P=0.016), higher mean post-treatment scores (P=0.028), and a greater increase from diagnosis to RC2 (P=0.021; **Fig.6H**). No significant differences were detected at diagnosis, aplasia, or recovery following the first induction cycle (**SFig.9E**). Although exploratory given the limited sample size and the expression of stromal CD90 beyond SPON1+ CARs, these observations suggest an association between stromal niche composition and clinical outcome in the context of BM remodeling.

## DISCUSSION

Despite recent advances in single-cell profiling of human BM stroma^11,36,40,42,43,45,66^, the identity and functional organization of BM-MSC subpopulations remain contested, largely because isolation protocols, anatomical sites, and analysis pipelines differ between studies. By profiling mechanically dissociated femoral heads without positive marker selection and integrating the resulting atlas with four published cohorts, we define stromal states reproducible across these boundaries.

Resolving CARs into three polarized states reframes what has been treated as a single population or classified inconsistently as Adipo-MSCs^42^, HAGEPs^40^, or left undefined^11,36^. Separating HSPC- and myeloid-supportive TNS3+ CARs from stress-responsive, lymphoid-associated EGR1+ CARs distinguishes two niche outputs that canonical CAR markers cannot. Because these states recur across independent cohorts, we name them by putative function rather than dataset of origin.

The EGR1+ CAR state warrants particular discussion, because immediate-early stress-response genes like *FOS*, *JUN*, and *EGR1* are often attributed to dissociation artifacts^88–90^. Three observations argue against this interpretation. First, RNAscope detected *EGR1*⁺*CXCL12*⁺ cells in intact fixed tissue, and their relative abundance shifted across AML treatment timepoints. Second, integration resolved stress-response CARs as a state recurring across cohorts generated with different isolation protocols, transcriptionally distinct from the inflammatory stromal populations described in AML^11^ or MM^36^. Third, EGR1 marks freshly isolated BM-MSCs^91^, and its overexpression enhances hematopoietic support^92^ and promotes anti-inflammatory phenotypes^93^. We therefore interpret EGR1+ CARs as a native stress-responsive state with putative lymphopoietic-supportive properties, while acknowledging that tissue handling may amplify the signature.

SPON1+ CARs emerge as a putative progenitor-like reticular intermediate, overlapping transcriptionally with THY1⁺ MSCs^42^, and linking fibroblastic and osteolineage progenitors to the polarized CAR states in our inferred trajectories. Their matrix-remodeling programs and increased representation in AML-remission BM are consistent with THY1⁺ profibrotic MSCs in aged marrow^66^ and fibro-inflammatory remodeling in clonal hematopoiesis^43,45^. Notably, ITGB8, which marks one of our fibroblastic subsets, activates latent TGF-β downstream of EBF1 to drive fibrotic remodeling of the niche^94^, suggesting a mechanism by which Fibro-MSCs could supply the TGF-β that SPON1+ CARs are predicted to receive. The inferred CAR origin also shifted with disease, from osteolineage toward fibroblastic states, suggesting that remodeling may draw from a different progenitor reservoir. Both relationships rest on trajectory inferences and await functional confirmation.

Our culture experiments highlight a translational challenge: conventional MSC expansion obscures native stromal heterogeneity, likely through selective outgrowth and transcriptional convergence. The partial retention of population-specific programs, together with the quasi-significant trend toward greater hematopoietic support by CD271⁺CD90⁻derived, MSCs suggests residual functional differences that subset-specific manufacturing might retain.

Stromal CD90 immunoreactivity immediately after induction chemotherapy was higher in AML patients who subsequently relapsed, suggesting that the composition of the regenerating niche may be relevant to outcome. Whether CD90^+^ stromal expansion reflects direct support of residual blasts or a niche state permissive to clonal re-emergence^43,66^ remains an open question.

Other limitations should be noted. Our cohort is predominantly female (7/8 donors) and older (median 61 years), potentially obscuring sex-^95,96^ or age-dependent^97–100^ stromal variation, while limited disease representation constrains condition-specific interpretations. Prospectively isolated, culture-expanded MSCs were profiled from a single donor. Larger cohorts, spatial transcriptomics, and functional perturbation would address these limitations.

Overall, this work defines human BM stromal organization at single-cell resolution, resolving CAR polarization, inferred lineage relationships, and transcriptional plasticity. By linking native stromal identities to functional heterogeneity and to exploratory clinical associations, our findings inform our understanding of niche remodeling in hematologic disease and the development of niche-informed therapeutic strategies.

## ACKNOWLEDGMENTS

We are deeply grateful to the patients and their families for their contribution to this study through the provision of bone marrow samples.

We thank the rest of the members of the Lab of Regenerative Hematopoiesis for their support, particularly Maria Chiara Galavotti for her expertise in immunofluorescence. We thank the Hematology Service at the Centre Hospitalier Universitaire Vaudois (CHUV) for clinical sample collection and patient recruitment, and the CHUV Pathology Service, in particular Dr. Nathalie Piazzon, for histological processing and pathology expertise. We thank Dr. Sara Ghorashian (University College London) for providing useful scientific discussions.

We gratefully acknowledge the technical support of the core facilities that enabled this work: the Flow Cytometry Facility at the University of Lausanne (UNIL), in particular Danny Labes, for assistance with flow cytometry and cell sorting; the Gene Expression Core Facility at the École Polytechnique Fédérale de Lausanne (EPFL), in particular Dr. Bastien Mangeat, for single-cell library preparation and sequencing; the Cellular Imaging Facility at UNIL, in particular Dr. Luigi Bozzo, for imaging support; and the MultiOmics Histology Core Facility team for assistance with histological processing and optimization of RNAscope protocols. Finaly, we thank Dr. Vincent Gardeux of the Laboratory of Systems Biology and Genetics at EPFL, for his guidance and expertise in computational biology and single-cell transcriptomics.

## AUTHOR CONTRIBUTIONS

O.N. and B.D. conceived the project, secured funding, and supervised the study. F.S. designed the patient recruitment strategy and ethical protocol. S.C. led the recruitment of control donors and procured femoral head samples during orthopedic surgeries. O.S., M.C., and S.B. recruited patients with hematological malignancies and oversaw clinical sample collection. L.d.L. provided pathology expertise and contributed to histological interpretation. C.B., with support from W.L., B.V.W.D., and S.F.L., performed all cell isolation experiments. W.L., C.B., and B.V.W.D. performed and interpreted the bioinformatic analyses. C.B. designed, performed, and analyzed all *in vitro* experiments. R.S. carried out the multiplex immunofluorescence imaging. E.B analyzed immunohistochemical results. J.S.D. optimized the RNAscope protocols and acquired the corresponding imaging data. C.B. and W.L. prepared all the figures. C.B. and W.L. prepared the original manuscript, C.B. prepared the revised manuscript, with critical input and revisions from O.N. and B.D. All authors reviewed and approved the final version.

