## Supplementary Figures and Methods for "Polarized reticular states define human bone marrow stromal cell organization across homeostasis and remodeling"

### SUPPLEMENTARY INFORMATION

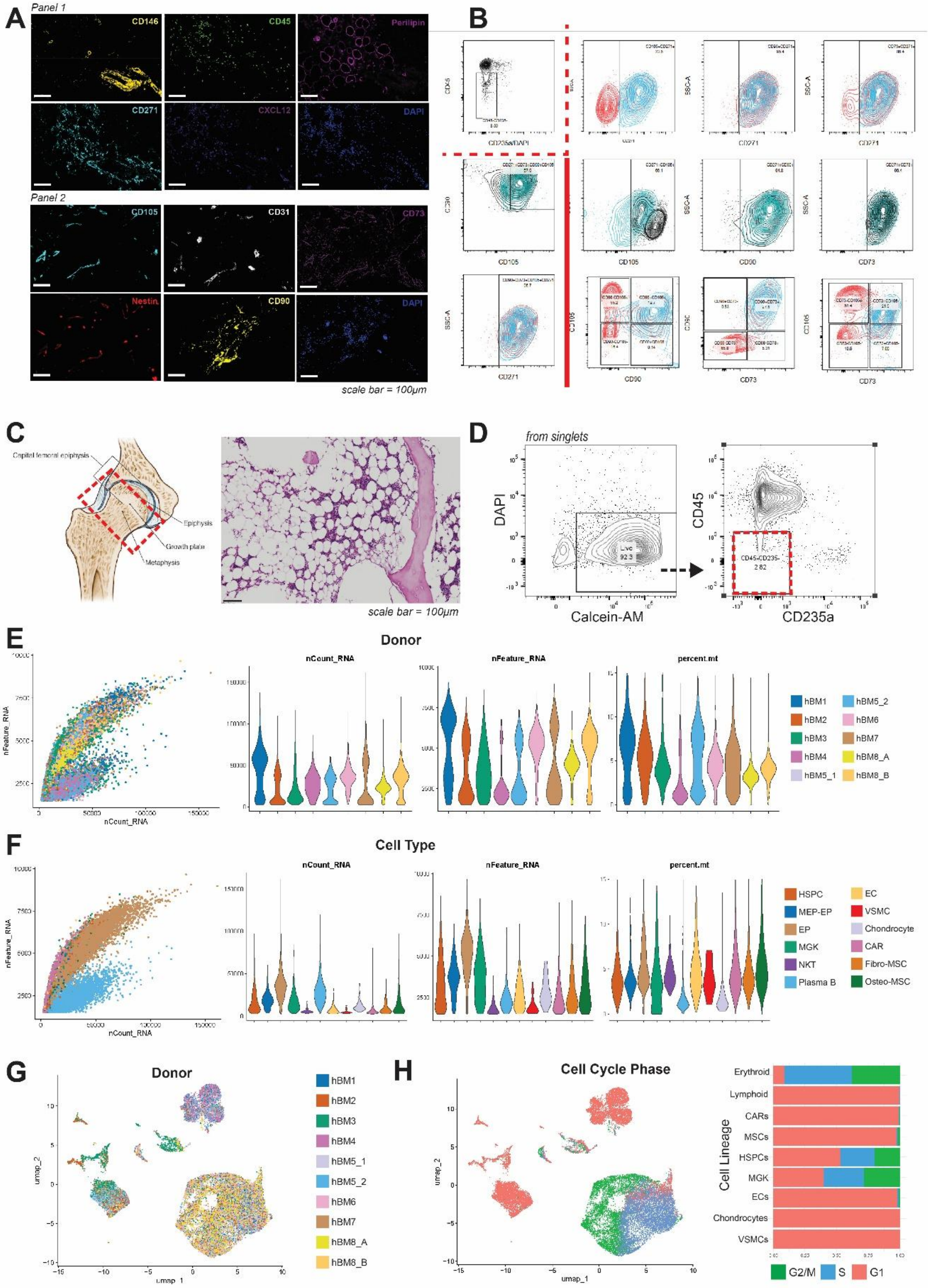

**Supplementary Figure 1. Quality control and validation for the lineage-negative bone marrow single-cell atlas.** (A) Individual channel images corresponding to the multiplex immunofluorescence panels in Figure 1A. Left panel: CD45, DAPI, perilipin-1, CD146, CXCL12, CD271. Right panel: CD31, DAPI, nestin, CD90, CD73, CD105. (B) Flow cytometric co-expression analysis of immunophenotypic stromal markers (CD271, CD90, CD73, CD105) within the lineage-negative ($CD45^-CD235a^-$) bone marrow mononuclear cell compartment. Top row: lineage-negative gated cells (first panel), followed by co-expression of CD271 within $CD105^+$, $CD73^+$, and $CD90^+$ subsets, respectively. Middle row: triple-positive ($CD105^+CD90^+CD73^+$) cells within $CD271^+$ lineage-negative cells (first panel), followed by reciprocal co-expression of CD105, CD73, and CD90 within $CD271^-$ lineage-negative cells. Bottom row: CD271 co-expression within triple-positive ($CD105^+CD90^+CD73^+$) lineage-negative cells (first panel), followed by CD271 co-expression within $CD90^+CD105^+$, $CD73^+CD90^+$, and $CD73^+CD105^+$ dual-positive lineage-negative cells. (C) Representative hematoxylin and eosin (H&E)-stained section of marrow derived from femoral head trabecular bone fragments. (D) Representative contour plot illustrating the fluorescence-activated cell sorting gating strategy used to enrich viable lineage-negative ($CD45^-CD235a^-$) cells prior to scRNA-seq. (E, F) Quality control metrics by donor (E) and by cell type (F): scatter plots of nCount versus nFeature (left) and violin plots of total unique molecular identifiers (nCount), number of detected genes (nFeature), and percentage of mitochondrial reads (percent.mt) (right). (G) UMAP visualization of the integrated hBM scRNA-seq atlas across donors. For donor hBM5, enriched cells were randomly split into two libraries, sequenced in a single batch, and pooled during analysis. For donor hBM8_AMLc, cells were obtained from the left (A) and right (B) femurs during separate surgical procedures on different days, sequenced as independent batches, and integrated during analysis.

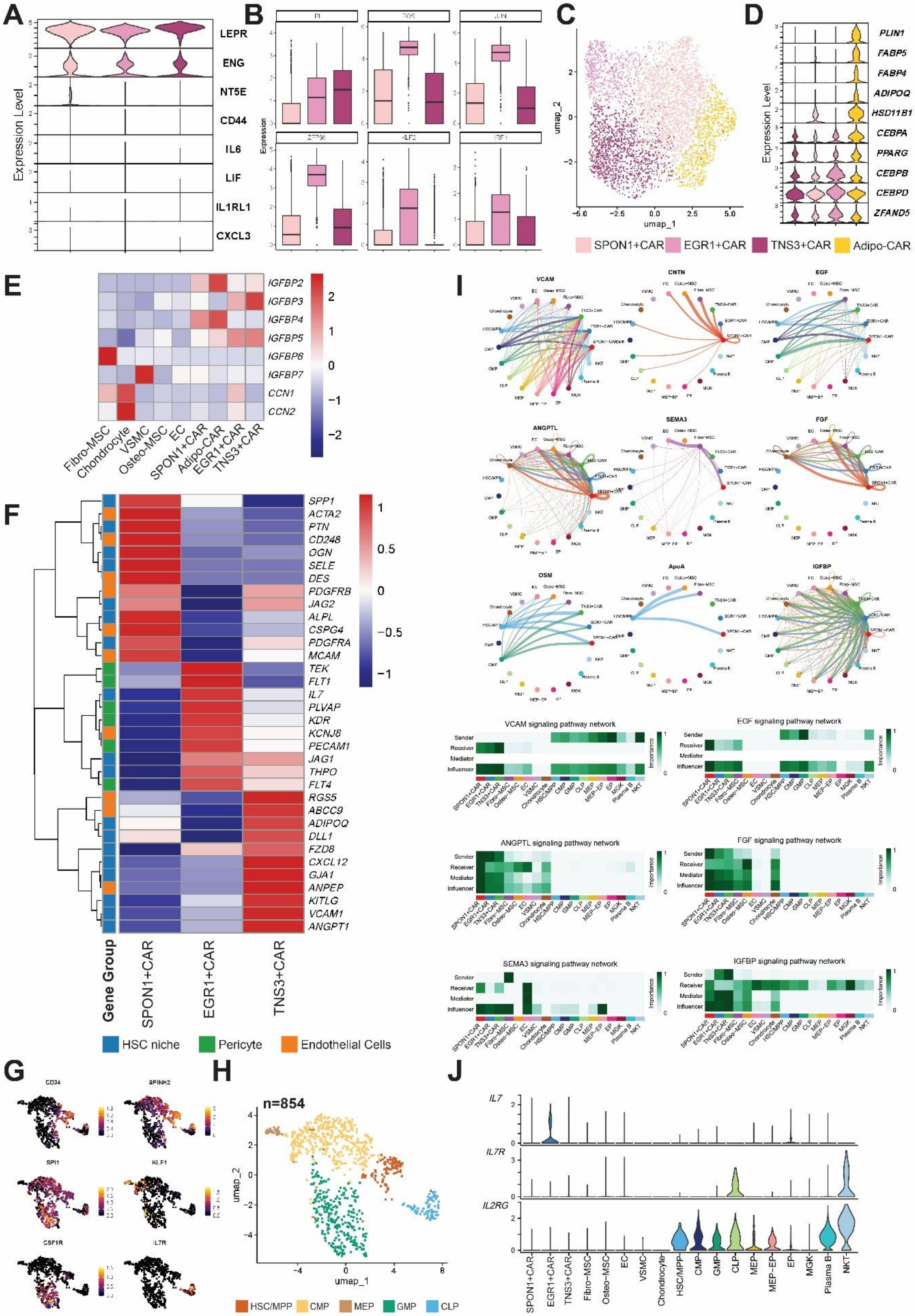

A
Expression Level
LEPR
ENG
NT5E
CD44
IL6
LIF
IL1RL1
CXCL3
B
Expression
FOS
JUN
ZFP36
KLF2
IRF1
C
umap_2
2
0
−2
−5.0 −2.5 0.0 2.5 5.0
umap_1
D
Expression Level
PLIN1
FABP5
FABP4
ADIPOQ
HSD11B1
CEBPA
PPARG
CEBPB
CEBPD
ZFAND5
SPON1+CAR
EGR1+CAR
TNS3+CAR
Adipo-CAR
E
IGFBP2
IGFBP3
IGFBP4
IGFBP5
IGFBP6
IGFBP7
CCN1
CCN2
2
1
0
−1
−2
Fibro-MSC
Chondrocyte
VSMC
Osteo-MSC
EC
SPON1+CAR
Adipo-CAR
EGR1+CAR
TNS3+CAR
F
SPP1
ACTA2
PTN
CD248
OGN
SELE
DES
PDGFRB
JAG2
ALPL
CSPG4
PDGFRA
MCAM
TEK
FLT1
IL7
PLVAP
KDR
KCNJ8
PECAM1
JAG1
THPO
FLT4
RGS5
ABCC9
ADIPOQ
DLL1
FZD8
CXCL12
GJA1
ANPEP
KITLG
VCAM1
ANGPT1
1
0.5
0
−0.5
−1
Gene Group
SPON1+CAR
EGR1+CAR
TNS3+CAR
HSC niche
Pericyte
Endothelial Cells
G
CD34
SPINK2
SPI1
KLF1
CSF1R
IL7R
H
n=854
umap_2
4
2
0
−2
−4
−4 0 4 8
umap_1
HSC/MPP
CMP
MEP
GMP
CLP
I
VCAM
EC Osteo−MSC Fibro−MSC TNS3+CAR EGR1+CAR SPON1+CAR NKT Plasma B MGK EP MEP−EP MEP CLP GMP CMP HSC/MPP Chondrocyte VSMC
CNTN
EC Osteo−MSC Fibro−MSC TNS3+CAR EGR1+CAR SPON1+CAR NKT Plasma B MGK EP MEP−EP MEP CLP GMP CMP HSC/MPP Chondrocyte VSMC
EGF
EC Osteo−MSC Fibro−MSC TNS3+CAR EGR1+CAR SPON1+CAR NKT Plasma B MGK EP MEP−EP MEP CLP GMP CMP HSC/MPP Chondrocyte VSMC
ANGPTL
EC Osteo−MSC Fibro−MSC TNS3+CAR EGR1+CAR SPON1+CAR NKT Plasma B MGK EP MEP−EP MEP CLP GMP CMP HSC/MPP Chondrocyte VSMC
SEMA3
EC Osteo−MSC Fibro−MSC TNS3+CAR EGR1+CAR SPON1+CAR NKT Plasma B MGK EP MEP−EP MEP CLP GMP CMP HSC/MPP Chondrocyte VSMC
FGF
EC Osteo−MSC Fibro−MSC TNS3+CAR EGR1+CAR SPON1+CAR NKT Plasma B MGK EP MEP−EP MEP CLP GMP CMP HSC/MPP Chondrocyte VSMC
OSM
EC Osteo−MSC Fibro−MSC TNS3+CAR EGR1+CAR SPON1+CAR NKT Plasma B MGK EP MEP−EP MEP CLP GMP CMP HSC/MPP Chondrocyte VSMC
ApoA
EC Osteo−MSC Fibro−MSC TNS3+CAR EGR1+CAR SPON1+CAR NKT Plasma B MGK EP MEP−EP MEP CLP GMP CMP HSC/MPP Chondrocyte VSMC
IGFBP
EC Osteo−MSC Fibro−MSC TNS3+CAR EGR1+CAR SPON1+CAR NKT Plasma B MGK EP MEP−EP MEP CLP GMP CMP HSC/MPP Chondrocyte VSMC
VCAM signaling pathway network
Sender Receiver Mediator Influencer
Importance 1 0
SPON1+CAR EGR1+CAR TNS3+CAR Fibro−MSC Osteo−MSC EC VSMC Chondrocyte HSC/MPP CMP GMP CLP MEP MEP−EP EP MGK Plasma B NKT
EGF signaling pathway network
Sender Receiver Mediator Influencer
Importance 1 0
SPON1+CAR EGR1+CAR TNS3+CAR Fibro−MSC Osteo−MSC EC VSMC Chondrocyte HSC/MPP CMP GMP CLP MEP MEP−EP EP MGK Plasma B NKT
ANGPTL signaling pathway network
Sender Receiver Mediator Influencer
Importance 1 0
SPON1+CAR EGR1+CAR TNS3+CAR Fibro−MSC Osteo−MSC EC VSMC Chondrocyte HSC/MPP CMP GMP CLP MEP MEP−EP EP MGK Plasma B NKT
FGF signaling pathway network
Sender Receiver Mediator Influencer
Importance 1 0
SPON1+CAR EGR1+CAR TNS3+CAR Fibro−MSC Osteo−MSC EC VSMC Chondrocyte HSC/MPP CMP GMP CLP MEP MEP−EP EP MGK Plasma B NKT
SEMA3 signaling pathway network
Sender Receiver Mediator Influencer
Importance 1 0
SPON1+CAR EGR1+CAR TNS3+CAR Fibro−MSC Osteo−MSC EC VSMC Chondrocyte HSC/MPP CMP GMP CLP MEP MEP−EP EP MGK Plasma B NKT
IGFBP signaling pathway network
Sender Receiver Mediator Influencer
Importance 1 0
SPON1+CAR EGR1+CAR TNS3+CAR Fibro−MSC Osteo−MSC EC VSMC Chondrocyte HSC/MPP CMP GMP CLP MEP MEP−EP EP MGK Plasma B NKT
J
IL7
2
0
IL7R
3
0
IL2RG
2
0
SPON1+CAR
EGR1+CAR
TNS3+CAR
Fibro−MSC
Osteo−MSC
EC
VSMC
Chondrocyte
HSC/MPP
CMP
GMP
CLP
MEP
MEP−EP
EP
MGK
Plasma B
NKT

**Supplementary Figure 2. Transcriptional heterogeneity and predicted signaling interactions of CAR subpopulations.** (A) Violin plots showing expression of canonical MSC markers and inflammation-associated markers (as reported in De Jong et al.) across CAR subpopulations. (B) Box plots of differentially expressed genes across CAR subpopulations. Boxes span the first to third quartile; center lines denote the median; whiskers extend to 1.5× the interquartile range. (C) UMAP embedding of CAR cells colored by clusters identified at higher resolution (R = 0.4) than in Figure 2A (R = 0.2). Within the THY1-CAR population, an adipo-CAR subset was defined by upregulation of adipogenic transcription factors (*CEBPA*, *PPARG*, *CEBPB*, *CEBPD*, *ZFAND5*) and expression of late adipolineage markers (*PLIN1*, *FABP5*, *FABP4*, *ADIPOQ*, *HSD11B1*). (D) Violin plots of adipose lineage marker and transcription factor expression across CAR subpopulations defined in (C). (E) Heatmap of average expression (gene-wise Z-score-scaled) of *IGFBP* family genes across non-hematopoietic populations. Genes with low or undetectable expression are omitted. *CCN1* and *CCN2* are alternative designations for *IGFBP10* and *IGFBP8*, respectively. (F) Heatmap of average expression (gene-wise Z-score-scaled) of human orthologs of murine HSC niche, pericyte, and endothelial cell-associated genes defined in Asada et al. (2017) across CAR subpopulations. (G, G) UMAP embedding of HSPC colored by subpopulation (G) and violin plots of markers associated with each HSPC subset (H): hematopoietic stem cells (HSC), multipotent progenitors (MPP), common myeloid progenitors (CMP), megakaryocyte–erythroid progenitors (MEP), granulocyte–macrophage progenitors (GMP), and common lymphoid progenitors (CLP). (I) Chord diagrams (left) of significant ligand–receptor interactions predicted by CellChat, with line thickness proportional to interaction probability and arrows indicating signaling directionality. Accompanying heatmaps (right) show signaling roles per cell population, with color intensity reflecting CellChat centrality scores quantifying each group's importance as a sender, receiver, or mediator. (J) Violin plots of ligand and receptor expression in the IL-2 signaling pathway across CAR subpopulations and other major cell types in the hBM atlas. (H) UMAP embedding of CAR cells colored by clusters identified at higher resolution (R = 0.4) than in Figure 2A (R = 0.2). Within the THY1-CAR population, an adipo-CAR subset was defined by upregulation of adipogenic transcription factors (*CEBPA*, *PPARG*, *CEBPB*, *CEBPD*, *ZFAND5*) and expression of late adipolineage markers (*PLIN1*, *FABP5*, *FABP4*, *ADIPOQ*, *HSD11B1*). (I) Violin plots of adipose lineage marker and transcription factor expression across CAR subpopulations defined in (H).

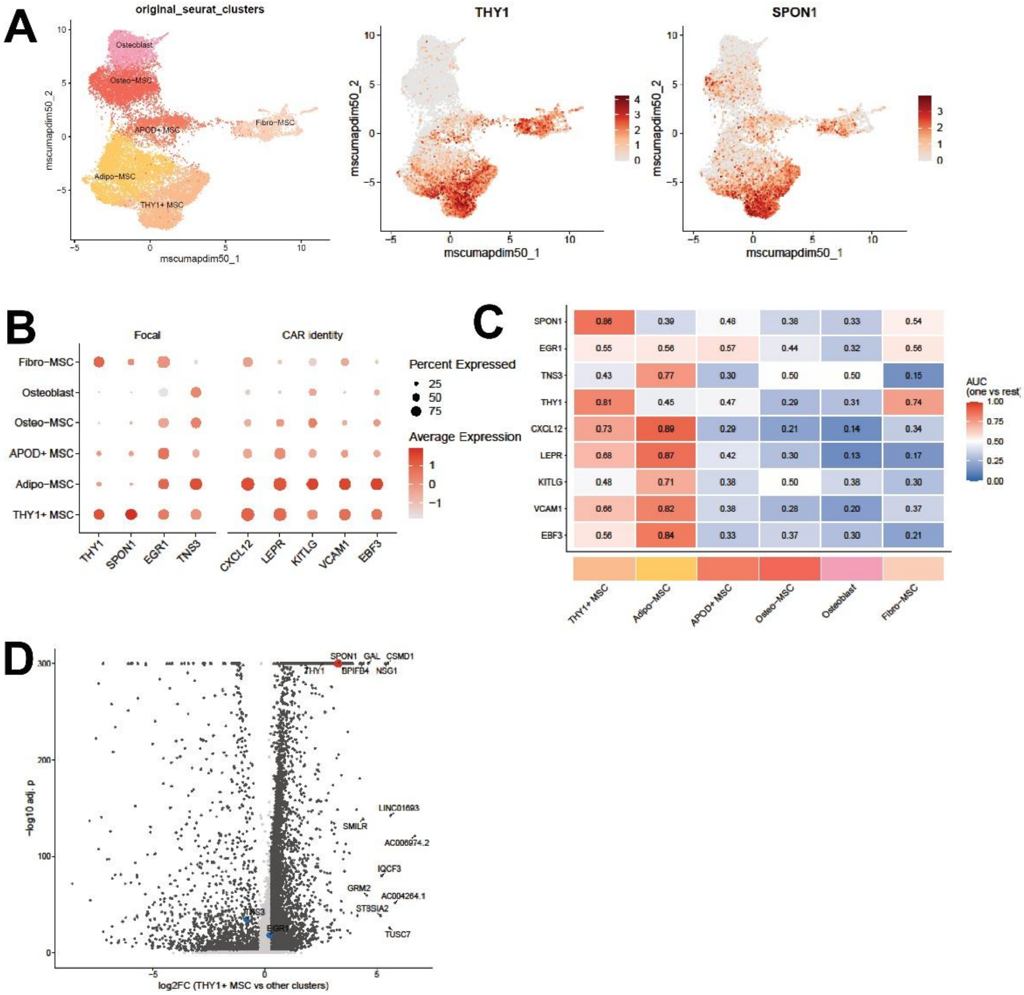



**Supplementary Figure 3. Transcriptional correspondence between $THY1^+$ MSCs and $SPON1^+$ CARs.** (A) UMAP embeddings of stromal populations from the Bandyopadhyay et al. dataset showing original cell annotations and the expression of THY1 and SPON1. (B) Dot plots showing the expression of CAR subpopulation markers and canonical CAR identity genes across stromal populations. Dot size represents the percentage of expressing cells, and color indicates average expression. (C) Heatmap of area under the receiver operating characteristic curve (AUC) values showing the discriminatory capacity of selected markers for each stromal population relative to all other populations. (D) Volcano plot showing differential gene expression between $THY1^+$ MSCs and the remaining stromal populations, highlighting selected CAR subpopulation markers.

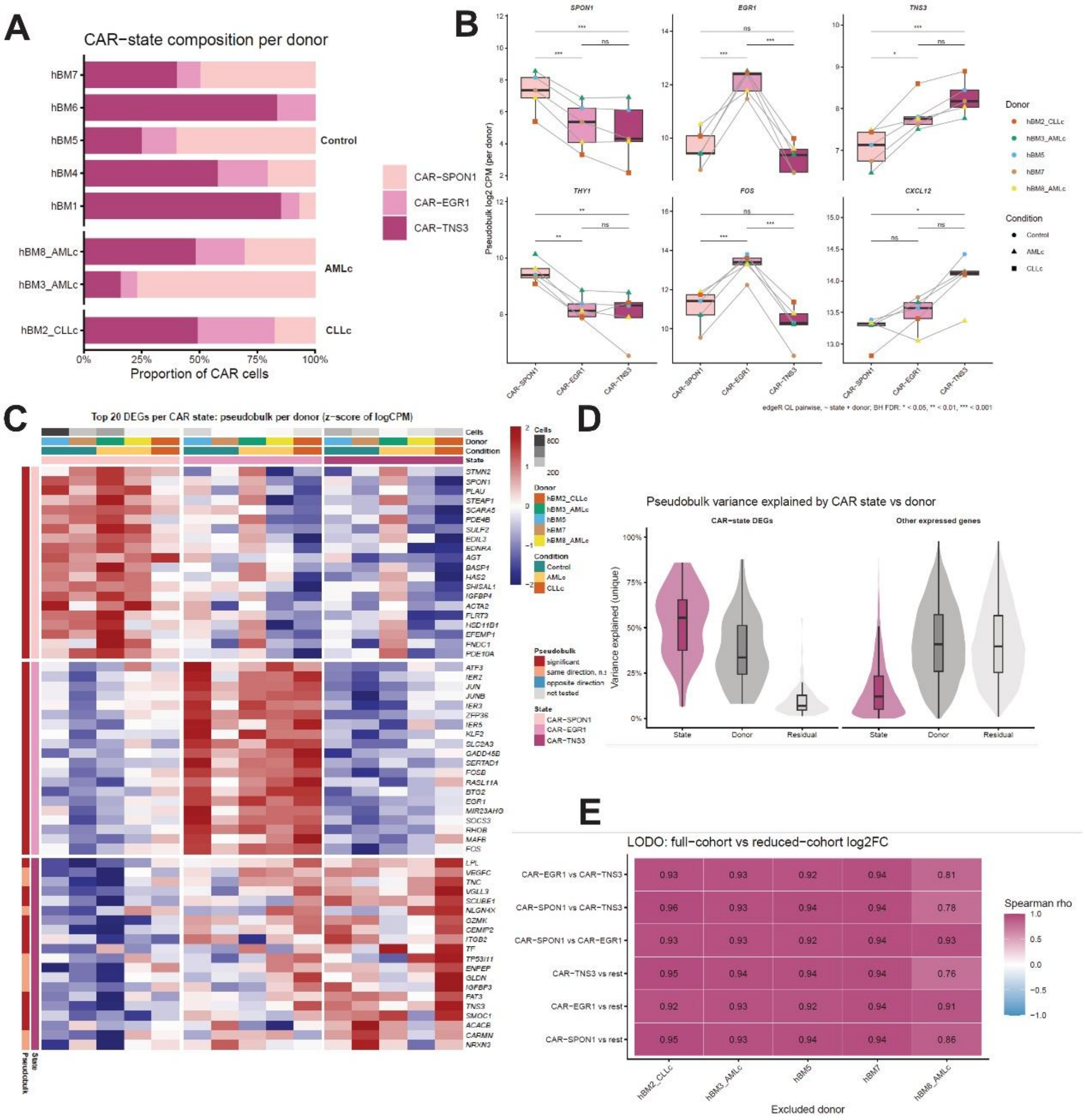


**Supplementary Figure 4. Inter-donor reproducibility and transcriptional robustness of CAR subpopulations.** (A) Relative proportions of the three CAR subpopulations per donor, grouped by clinical condition. Frequencies are expressed relative to the total number of CAR cells within each donor. (B) Donor-level pseudobulk expression of selected CAR subpopulation markers (SPON1, EGR1, TNS3, THY1, FOS, and CXCL12), expressed as $\log_2$ counts per million (CPM). Connected points represent individual donors. Statistical comparisons were performed using edgeR quasi-likelihood models accounting for donor identity, with Benjamini–Hochberg correction for multiple testing; ns, not significant; *, adjusted $P < 0.05$; **, adjusted $P < 0.01$; ***, adjusted $P < 0.001$. (C) Heatmap of the top 20 differentially expressed genes per CAR subpopulation across donor-level pseudobulk profiles, expressed as z-scores of logCPM. (D) Distribution of gene expression variance explained by CAR subpopulation identity and donor identity, alongside residual variance, for CAR subpopulation-specific differentially expressed genes and other expressed genes. (E) Leave-one-donor-out (LODO) sensitivity analysis showing Spearman correlations between $\log_2$ fold changes obtained from the full and reduced donor cohorts across pairwise and one-versus-rest comparisons of CAR subpopulations.

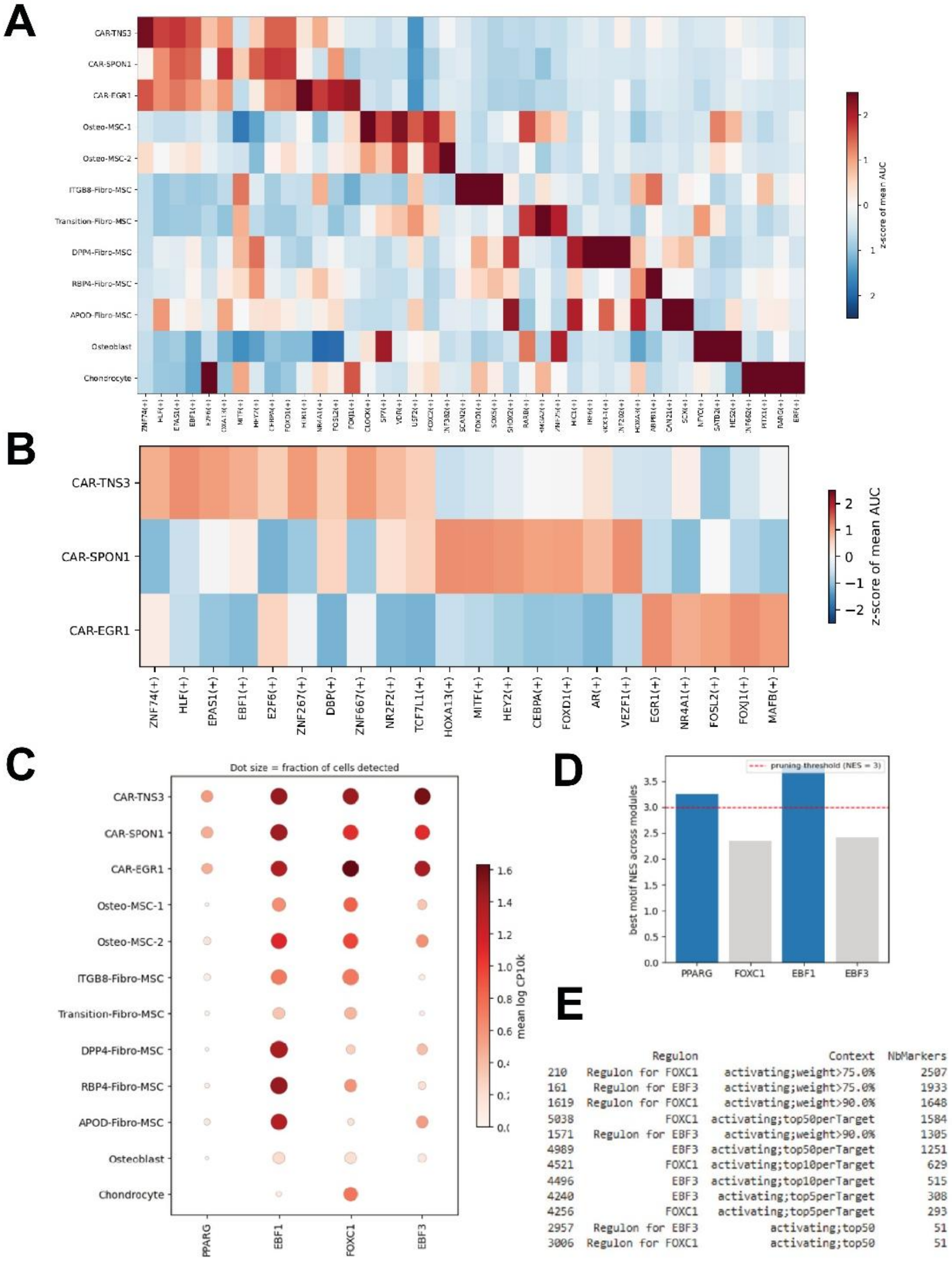



**E**

| | Regulon | Context | NbMarkers |
|---|---|---|---|
| 210 | Regulon for FOXC1 | activating;weight>75.0% | 2507 |
| 161 | Regulon for EBF3 | activating;weight>75.0% | 1933 |
| 1619 | Regulon for FOXC1 | activating;weight>90.0% | 1648 |
| 5038 | FOXC1 | activating;top50perTarget | 1584 |
| 1571 | Regulon for EBF3 | activating;weight>90.0% | 1305 |
| 4989 | EBF3 | activating;top50perTarget | 1251 |
| 4521 | FOXC1 | activating;top10perTarget | 629 |
| 4496 | EBF3 | activating;top10perTarget | 515 |
| 4240 | EBF3 | activating;top5perTarget | 308 |
| 4256 | FOXC1 | activating;top5perTarget | 293 |
| 2957 | Regulon for EBF3 | activating;top50 | 51 |
| 3006 | Regulon for FOXC1 | activating;top50 | 51 |

**Supplementary Figure 5. Transcriptional regulatory networks underlying human BM stromal heterogeneity.** (A) Heatmap of selected transcription factor regulon activities inferred using SCENIC across BM stromal subpopulations, expressed as z-scores of mean regulon AUC. (B) Heatmap highlighting distinct regulon activity profiles across the three CAR subpopulations. (C) Dot plot showing the expression of selected transcription factors (PPARG, EBF1, FOXC1, and EBF3) across stromal subpopulations. Dot size represents the fraction of expressing cells, and color indicates mean log-normalized expression. (D) Maximum motif enrichment scores for selected transcription factors across candidate regulatory modules. The dashed line indicates the motif-pruning threshold (normalized enrichment score, NES = 3). (E) Candidate regulatory modules associated with FOXC1 and EBF3, showing their regulatory context and number of associated markers

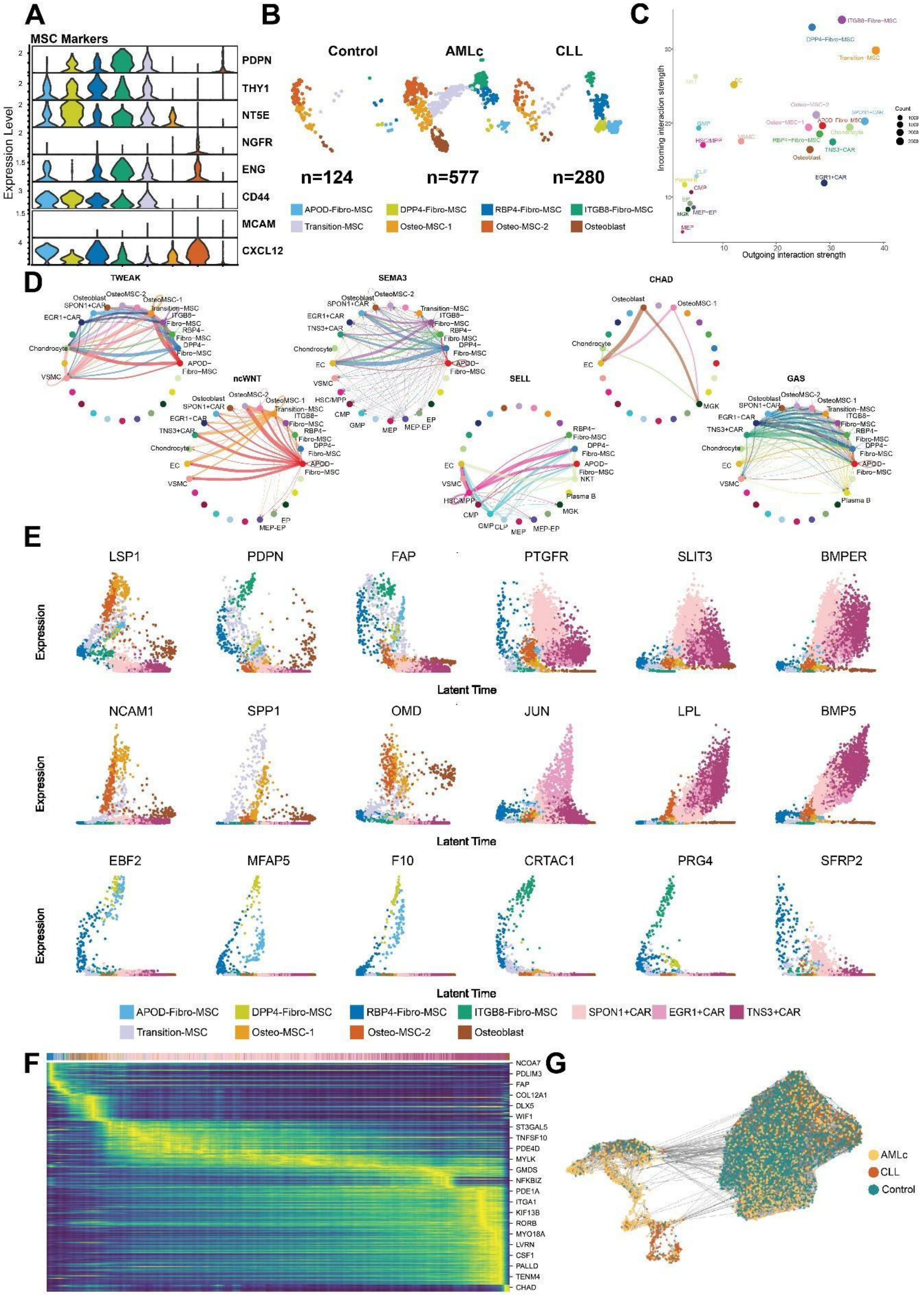

A
MSC Markers
Expression Level
2
PDPN
2
THY1
2
NT5E
2
NGFR
1.5
ENG
3
CD44
1.5
MCAM
4
CXCL12
B
Control
n=124
AMLc
n=577
CLL
n=280
APOD-Fibro-MSC
DPP4-Fibro-MSC
RBP4-Fibro-MSC
ITGB8-Fibro-MSC
Transition-MSC
Osteo-MSC-1
Osteo-MSC-2
Osteoblast
C
Incoming interaction strength
30
20
10
Outgoing interaction strength
10
20
30
40
ITGB8−Fibro−MSC
DPP4−Fibro−MSC
Transition−MSC
NKT
EC
Osteo−MSC−2
SPON1+CAR
APOD−Fibro−MSC
Osteo−MSC−1
Chondrocyte
GMP
HSC/MPP
VSMC
RBP4−Fibro−MSC
TNS3+CAR
Osteoblast
EGR1+CAR
CLP
Plasma B
CMP
EP
MGK
MEP−EP
MEP
Count
1000
1500
2000
2500
D
TWEAK
OsteoMSC-2
Osteoblast
OsteoMSC-1
SPON1+CAR
Transition−MSC
EGR1+CAR
ITGB8−Fibro−MSC
RBP4−Fibro−MSC
Chondrocyte
DPP4−Fibro−MSC
APOD−Fibro−MSC
VSMC
ncWNT
OsteoMSC-2
Osteoblast
OsteoMSC-1
SPON1+CAR
Transition−MSC
EGR1+CAR
ITGB8−Fibro−MSC
TNS3+CAR
RBP4−Fibro-MSC
Chondrocyte
DPP4−Fibro-MSC
EC
APOD−Fibro−MSC
VSMC
EP
MEP-EP
SEMA3
OsteoMSC-2
Osteoblast
SPON1+CAR
Transition−MSC
EGR1+CAR
ITGB8−Fibro−MSC
TNS3+CAR
RBP4−Fibro-MSC
Chondrocyte
DPP4−Fibro-MSC
EC
APOD−Fibro−MSC
VSMC
HSC/MPP
CMP
GMP
MEP
MEP-EP
EP
SELL
RBP4−Fibro-MSC
DPP4−Fibro-MSC
EC
APOD−Fibro−MSC
VSMC
NKT
HSC/MPP
Plasma B
CMP
MGK
GMP
CLP
MEP
MEP-EP
CHAD
Osteoblast
OsteoMSC-1
Chondrocyte
EC
MGK
GAS
OsteoMSC-2
Osteoblast
OsteoMSC-1
SPON1+CAR
Transition−MSC
EGR1+CAR
ITGB8−Fibro−MSC
TNS3+CAR
RBP4−Fibro-MSC
Chondrocyte
DPP4−Fibro-MSC
EC
APOD−Fibro−MSC
VSMC
Plasma B
E
Expression
LSP1
PDPN
FAP
PTGFR
SLIT3
BMPER
Latent Time
Expression
NCAM1
SPP1
OMD
JUN
LPL
BMP5
Latent Time
Expression
EBF2
MFAP5
F10
CRTAC1
PRG4
SFRP2
Latent Time
APOD-Fibro-MSC
DPP4-Fibro-MSC
RBP4-Fibro-MSC
ITGB8-Fibro-MSC
SPON1+CAR
EGR1+CAR
TNS3+CAR
Transition-MSC
Osteo-MSC-1
Osteo-MSC-2
Osteoblast
F
NCOA7
PDLIM3
FAP
COL12A1
DLX5
WIF1
ST3GAL5
TNFSF10
PDE4D
MYLK
GMDS
NFKBIZ
PDE1A
ITGA1
KIF13B
RORB
MYO18A
LVRN
CSF1
PALLD
TENM4
CHAD
G
AMLc
CLL
Control

**Supplementary Figure 6. MSC subpopulation characterization and RNA velocity dynamics.** (A) Violin plots of normalized expression of canonical MSC markers and cluster-specific markers across MSC subpopulations defined in Figure 4A. (B) UMAP embeddings of MSC cells colored by cluster and split by condition. (C) Scatter plot of incoming versus outgoing CellChat interaction strengths per cell population, aggregated across all significant signaling pathways. Dot size reflects the number of contributing pathways. (D) Chord diagrams of significant ligand–receptor interactions predicted by CellChat, with line thickness proportional to interaction probability and arrows indicating signaling directionality from source to target. (E) Expression dynamics of additional state-specific and state-driving genes across MSC and CAR cells ordered by latent time (early to late, left to right). Expression values represent the sum of spliced and unspliced transcripts. Cells are colored by cluster. (F) Heatmap of dynamic gene expression across RNA velocity-inferred latent time. The top 300 genes ranked by fit likelihood are shown. Columns represent individual MSC or CAR cells ordered by latent time, with expression smoothed using a 100-cell convolution window. The top annotation bar indicates subpopulation identity, colored as in Figures 2A and 4A. (G) RNA velocity graph of MSC and CAR populations overlaid on the UMAP from Figure 4E–F, showing all velocity-inferred cell-to-cell transitions. Cells are colored by condition.

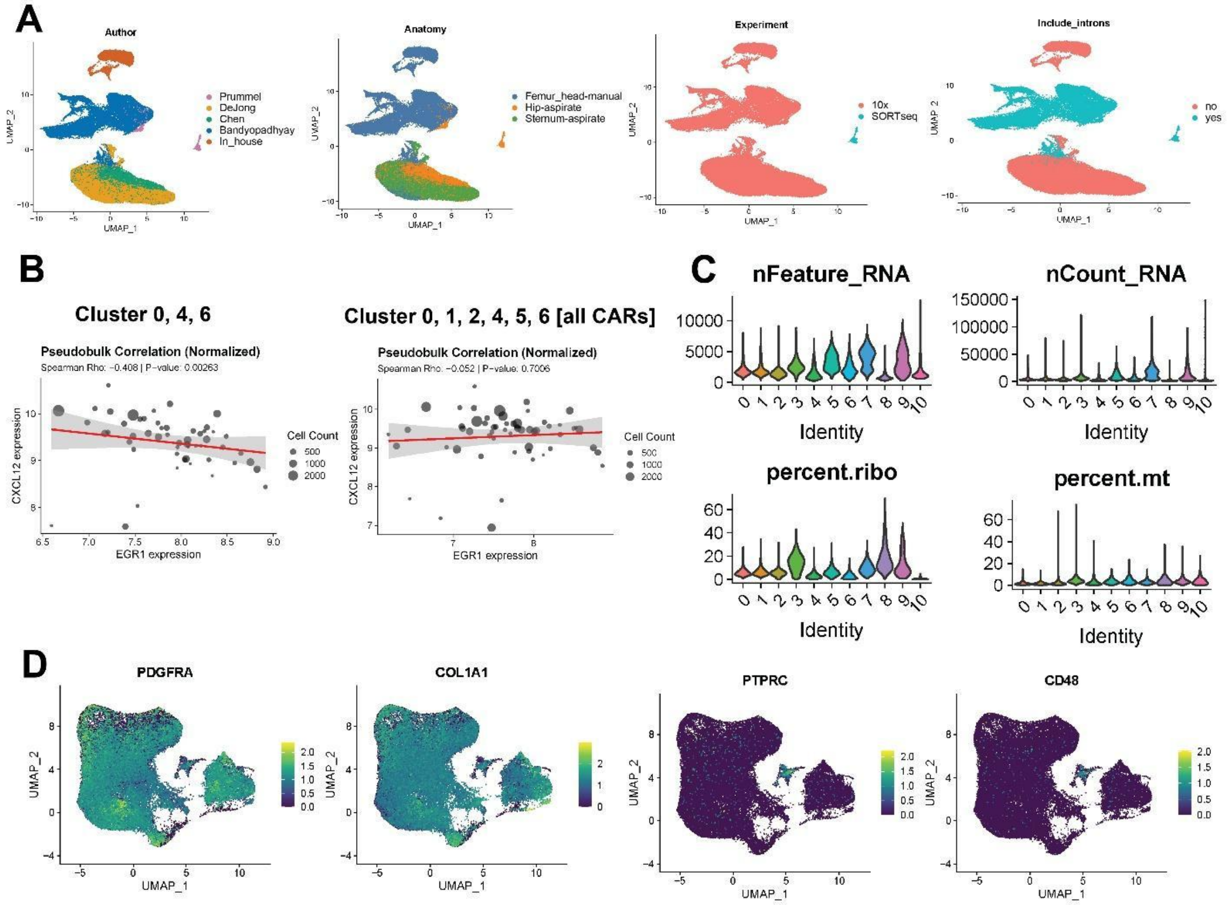


**Supplementary Figure 7. Integration benchmarking and quality control of the cross-dataset MSC atlas. (**A) UMAP plots of batch-uncorrected merging of the five independent MSC datasets, colored by dataset (Author), anatomical source, single-cell sequencing methods, and inclusion of intronic reads during UMI counting. (B) Correlation of normalized *CXCL12* and *EGR1* pseudobulk expression within integrated clusters 0, 4, and 6 (left) and across all CAR populations (right). (C) Violin plots of quality control metrics, including number of features (nFeature_RNA), number of counts (nCount_RNA), percentage of ribosomal (percent.ribo) or mitochondrial (percent.mt) gene expressions, across clusters of integrated dataset. (D) Normalized expressions of stromal (*PDGFRA*, *COL1A1*) and hematopoietic (*PTPRC*, *CD48*) markers in the integrated dataset.

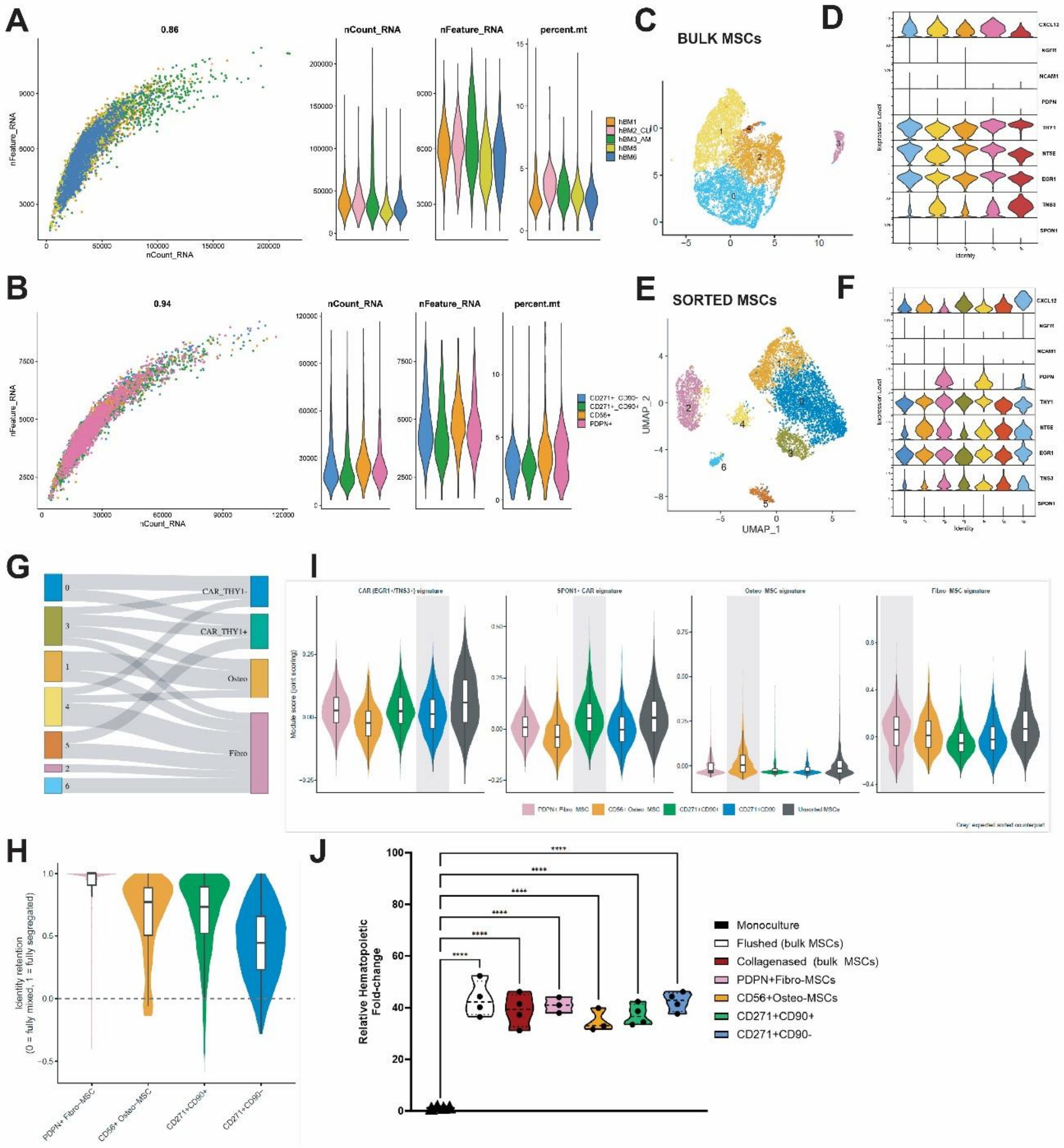


**Supplementary Figure 8. Extended characterization of transcriptional convergence and functional properties of culture-expanded BM-MSCs.** (A, B) Quality control and CellPlex multiplexing of culture-expanded bulk and prospectively isolated BM-MSCs profiled by scRNA-seq at passage 2. (C, D) Extended characterization of native stromal marker expression across bulk-expanded BM-MSCs from five donors. (E, F) Transcriptional distribution and marker expression of independently expanded stromal fractions derived from prospectively isolated $PDPN^{+}$, $CD56^{+}$, $CD271^{+}CD90^{+}$, and $CD271^{+}CD90^{-}$ cells from a single control donor. (G) Mapping of prospectively isolated stromal populations onto transcriptionally defined clusters following culture expansion, illustrating the contribution of different sorted fractions to convergent transcriptional states. (H) Quantification of transcriptional identity retention using the proportion of 30 nearest neighbors sharing the same original sorting identity, corrected for expected mixing based on population abundance. Scores of 0 and 1 represent random mixing and complete segregation, respectively. (I) Area under the receiver operating characteristic curve (AUC) quantifying the discriminatory capacity of native stromal transcriptional signatures across culture-expanded sorted fractions. Signatures were refined by excluding immediate-early response and leukocyte-associated genes. An AUC of 0.5 indicates no discriminatory capacity. (J) Hematopoietic cell expansion following 12-day co-culture of human $CD34^{+}$ hematopoietic cells with culture-expanded stromal populations, relative to hematopoietic monoculture.

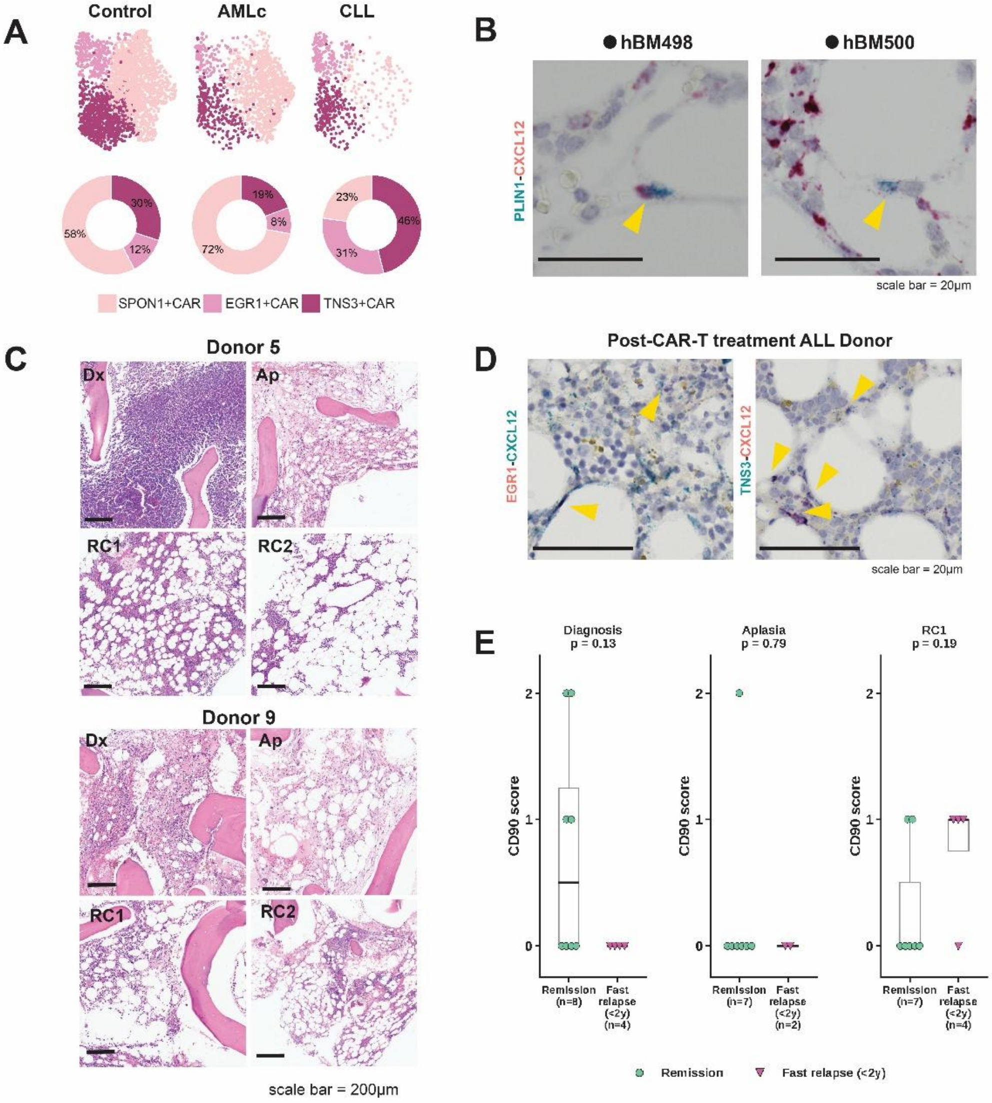


**Supplementary Figure 9. CAR subpopulation distribution across conditions and complementary in situ characterization of BM remodeling.** (A) UMAP embeddings (top) and annular plots (bottom) showing the distribution and relative proportions of CAR subpopulations across control, AMLc, and CLL conditions. Frequencies are expressed relative to the total number of CAR cells within each condition. (B) Representative chromogenic duplex RNAscope images from two control donors showing $PLIN1^{+}CXCL12^{+}$ cells in trabecular bone sections. Scale bar, 20 µm. (C) Representative H&E-stained BM trephine biopsy sections from two AML donors across induction therapy time points: diagnosis (Dx), peak aplasia (Ap), recovery after first induction (RC1), and recovery after second induction (RC2). Scale bar, 200 µm. (D) Representative chromogenic duplex RNAscope images showing $EGR1^{+}CXCL12^{+}$ and $TNS3^{+}CXCL12^{+}$ CARs in BM from an acute lymphoblastic leukemia (ALL) donor following CAR-T cell therapy. Arrowheads indicate representative double-positive cells. Scale bar, 20 µm. (E) Semi-quantitative assessment of stromal CD90 expression at diagnosis, peak aplasia, and RC1 in AML patients stratified by clinical outcome (remission versus relapse within two years). Statistical comparisons were performed using two-sided Mann–Whitney U tests at the patient level, with sample sizes and P values indicated.

#### Supplementary Table 1. List of donors for scRNA-seq studies and *in situ* RNA hybridization.

| Internal Code | Collection Date | Gender | Age | Condition | Fresh scRNA-seq | In vitro expansion scRNA-seq | Batch multiplexing | RNAscope |
|---|---|---|---|---|---|---|---|---|
| **hBM301** | Q1/2021 | F | 58 | Control | hBM1 | yes | multiplex_A | no |
| **hBM308** | Q2/2021 | F | 66 | CLL | hBM2_CLL | yes | multiplex_A | no |
| **hBM309** | Q2/2021 | F | 60 | AMLc | hBM3_AMLc | yes | multiplex_A | no |
| **hBM334** | Q3/2021 | F | 62 | Control | hBM4 | no | no | no |
| **hBM335** | Q3/2021 | F | 79 | Control | hBM5 | yes | multiplex_B | no |
| **hBM355** | Q4/2021 | M | 50 | Control | hBM6 | no | no | no |
| **hBM356** | Q4/2021 | F | 78 | Control | hBM7 | yes | multiplex_B | yes |
| **hBM439** | Q1/2023 | F | 43 | AMLc | hBM8_AMLc1 | no | no | no |
| **hBM453** | Q2/2023 | F | 43 | AMLc | hBM8_AMLc2 | no | no | no |
| **hBM498** | Q4/2023 | F | 73 | Control | NA | no | no | yes |
| **hBM500** | Q1/2024 | M | 92 | Control | NA | no | no | yes |
| **hBM538** | Q3/2024 | F | 53 | Control | NA | yes | multiplex C | no |

### SUPPLEMENTARY METHODS

#### Sample preparation: additional details

Trabecular bone fragments were scraped from the epiphyseal and metaphyseal sections of the femoral head and stored in PBS (Gibco, Cat# 10010023) with 1 mM EDTA for transport between the operating room and the cell processing facility. The remaining fragments were cut, washed, and crushed using a mortar and pestle, then flushed with PBS-EDTA until the fragments appeared white.

After Ficoll-Paque (Sigma, Cat# GE17-1440-03) gradient separation, mononuclear cells were treated with red blood cell lysis buffer (BioLegend, Cat# 420301), and the non-hematopoietic compartment was enriched by immunomagnetic depletion of CD45+ and CD235a+ cells using Miltenyi microbeads (Miltenyi Biotec, Cat# 130-045-801 and Cat# 130-050-501). The eluate was concentrated by centrifugation at 400 × g for 5 minutes and resuspended in FACS buffer (PBS + 1 mM EDTA + 1% FBS).

For a subset of donors, flushed bone fragments were subjected to enzymatic digestion with 1 mg/mL collagenase II (Sigma, Cat# C6885) and DNase I (Sigma, Cat# DN25) in PBS supplemented with 20% FBS for 1 hour at 37°C. The cell suspension was filtered through a 40 µm cell strainer (Corning, Cat# 431750), and the bone fragments were washed with PBS + 1 mM EDTA. The collected suspension was centrifuged and resuspended in FACS buffer.

#### Flow cytometry and prospective isolation

For sorting of live non-hematopoietic cells from fresh BM, enriched cells were stained for 30 minutes at room temperature with anti-CD45-PE (BioLegend, Cat# 304039), anti-CD235a-BV421 (BioLegend, Cat# 349132), anti-CD105-PE-Cy7 (BioLegend, Cat# 349132), anti-CD90-AF700 (BioLegend, Cat# 328120), and Calcein-AM (BioLegend, Cat# 425201). Cells were washed, centrifuged at 400 × g for 5 minutes, resuspended in FACS buffer, and counterstained with DAPI (Thermo Fisher, Cat# 425201). Fluorescence-minus-one (FMO) controls were used to set sorting gates.

For sorting of MSC sub-compartments, MNCs were stained with anti-PDPN-APC (BioLegend, Cat# 337022), anti-CD56-APC-Cy7 (BioLegend, Cat# 362512), anti-CD271-PE (BioLegend, Cat# 345106), anti-CD90-AF700 (BioLegend, Cat# 328120), anti-CD45-BV421 (BioLegend, Cat# 368522), and anti-CD235a-BV421 (BioLegend, Cat# 349132). Live, lineage-negative cells (CD45−/CD235a−, Calcein+/DAPI−) were identified within the Lin− compartment and sorted into four subpopulations: PDPN+, CD56+, PDPN−CD56−CD271+CD90+, and PDPN−CD56−CD271+CD90−. Cells were sorted directly into MesenCult MSC Growth Medium (STEMCELL Technologies, Cat# 05411).

#### Multiplex Immunofluorescence

Multiplex immunofluorescence was performed using the Ventana Discovery ULTRA automated staining platform (Roche Diagnostics, Rotkreuz, Switzerland). All steps were performed automatically using Ventana reagents unless otherwise specified. Dewaxed and rehydrated 4 µm paraffin sections were subjected to heat-induced antigen retrieval using CC1 solution for 32 minutes at 95°C. Primary antibodies were sequentially applied and detected using rabbit- or mouse-specific ImmPRESS HRP reagents (ready-to-use; Vector Laboratories), followed by incubation with fluorescent tyramides. Heat denaturation using CC2 solution was performed after each detection cycle.

For the second multiplex panel, primary antibodies were applied in the following sequence: rabbit anti-CD90/THY1 (1:50, clone EPR3132, Abcam, ab92574), mouse anti-CD31 (1:50, clone JC70A, Agilent, M0823), rabbit anti-CD105 (1:900, Abcam, ab169545), rabbit anti-Nestin (1:3000, Abcam, ab176571), and rabbit anti-CD73/NT5E (1:100, clone D7F9A, Cell Signaling Technology, 13160S). The first multiplex panel comprised antibodies against CD146, CD45, Perilipin, CD271, and CXCL12 [antibody references, dilutions, and staining sequence to be included]. Sections were counterstained with DAPI and mounted using Fluoromount-G (Bioconcept, 0100-01).

#### RNAscope in situ hybridization

The RNAscope 2.5 HD Duplex Assay (Bio-Techne, Cat# 322500) was performed on 4 µm paraffin sections according to the manufacturer's instructions. Sections were hybridized for 2 hours at 40°C with the 3-Plex negative control probe (Bio-Techne, Cat# 320871) or combinations of the following probes: Hs-CXCL12-C1 or -C2 (Cat# 422991), Hs-SPON1-C1 (Cat# 535931), Hs-PLIN1-C1 (Cat# 1168841), Hs-TNS3-C1 (Cat# 1275481), Hs-PDPN-C1 (Cat# 539751), Hs-THY1-C1 (Cat# 430611), Hs-EGR1-C2 (Cat# 457611-C2), Hs-ACTA2-C2 (Cat# 444771-C2), and Hs-FAP-C2 (Cat# 411971-C2). The C1 and C2 channels were developed in green and red, respectively.

Sections were counterstained with diluted Harris hematoxylin for 3 seconds, dried at 60°C for 15 minutes, cleared in xylene, and mounted using VectaMount (Vector Laboratories, Cat# H-5000). Slides were digitized using a Zeiss AxioScan 7 at 20× magnification, and downstream image analysis was performed using QuPath (v0.5.1).

#### Histological assessment and quantification of CAR subpopulations

Chromogenic duplex RNAscope images were analyzed to assess the distribution and relative abundance of transcriptionally defined CAR subpopulations in control and remodeled BM. $EGR1^{+}CXCL12^{+}$ and $TNS3^{+}CXCL12^{+}$ cells were quantified and expressed as a percentage of the total number of $CXCL12^{+}$ cells within the analyzed tissue regions. PLIN1 and CXCL12 co-expression was assessed to identify adipocyte-associated CXCL12-expressing cells.

BM cellularity and adiposity were assessed in H&E-stained trephine biopsy sections obtained at diagnosis (Dx), peak aplasia (Ap), recovery after first induction (RC1), and recovery after second induction (RC2). [Specify tissue area selection, quantification procedure, and positivity criteria.]

#### Semi-quantitative assessment of stromal CD90 expression

Stromal CD90 expression was assessed semi-quantitatively in BM trephine biopsy sections using a three-tier scoring system (0–2) based on the extent of stromal CD90 immunoreactivity. Representative examples of each scoring category are provided in Figure 6G. [Specify staining protocol, scoring criteria, number of evaluators, and whether scoring was performed blinded to clinical outcome.

For exploratory comparisons with clinical outcome, AML patients were stratified into remission and early-relapse groups, with early relapse defined as relapse within two years. Scores were compared between groups at individual treatment time points. Additional comparisons included the mean post-treatment CD90 score and the change in score between diagnosis and RC2 (ΔRC2−Dx). Analyses were performed at the patient level using two-sided Mann–Whitney U tests and included patients with available measurements for the respective comparisons.

#### In vitro expansion of BM-MSCs

Ficoll-isolated MNCs or enriched non-hematopoietic ($CD45^-/CD235a^-$) cells were plated in T25 or T75 flasks at densities ranging from 10,000 to 100,000 cells/$cm^2$ in maintenance medium consisting of MEMα GlutaMAX (Gibco, Cat# 32561-037) supplemented with 10% FBS, 1% penicillin-streptomycin (Gibco, Cat# 15140-122), and 1 ng/mL FGF-2 (Sigma, Cat# F0291). Cultures were maintained at 37°C with 5% $CO_2$ and allowed to adhere for 2–7 days. Medium was replaced twice weekly, and cells were passaged upon reaching 85–90% confluency.

For scRNA-seq of cultured cells, passage 2 BM-MSCs were dissociated with 0.05% trypsin (Gibco) for 5 minutes at 37°C. Trypsin was neutralized with maintenance medium, and cells were centrifuged at 400 × g for 5 minutes, resuspended in FACS buffer, and counted using Trypan blue and a hemocytometer. For each sample, 100,000 cells were tagged using the CellPlex Kit (10x Genomics) according to the manufacturer's instructions before pooling at a 1:1:1:1 ratio and loading onto the Chromium Chip G (Cat# 1000127). Libraries were prepared using the Chromium Next GEM Single Cell 3′ GEM, Library & Gel Bead Kit v3.1 (Cat# 1000121).

#### Fibroblastic colony-forming unit assay

The clonogenic capacity of prospectively isolated stromal subpopulations was assessed using fibroblastic colony-forming unit (CFU-F) assays. Sorted $PDPN^+$, $CD56^+$, $CD271^+CD90^+$, and $CD271^+CD90^-$ cells were seeded under adherent culture conditions and maintained until colony formation. Colonies were enumerated, and CFU-F frequencies were normalized to the number of cells initially seeded. [Specify seeding density, culture medium, assay duration, staining procedure, and minimum colony size.] Statistical comparisons between subpopulations were performed using one-way ANOVA with multiple comparisons.

#### Hematopoietic support assay

Hematopoietic stem and progenitor cells (HSPCs) were isolated from buffy coats obtained from Interregionale Blutspende SRK. MNCs were isolated by Ficoll-Paque gradient separation followed by red blood cell lysis, as described above. $CD34^{+}$ HSPCs were enriched using the CD34 MicroBead UltraPure Kit (Miltenyi Biotec, Cat# 130-100-453) according to the manufacturer's instructions. Purified cells were resuspended in IMDM supplemented with 5% FBS and 10 ng/mL each of SCF, TPO, and FLT3L (PeproTech, Cat# 300-07, 300-18, and 300-19, respectively). Enrichment purity was confirmed to be >85% by flow cytometry.

For co-culture assays, expanded BM-MSCs were seeded at 30,000 cells/$cm^2$ in 48-well plates in maintenance medium. Twenty-four hours after attachment, half the medium was removed, and $CD34^{+}$ HSPCs were seeded onto the stromal monolayer at a 1:10 ratio (HSPC:seeded stroma). Co-cultures were maintained at 37°C with 5% $CO_2$ for 12 days, with the addition of 100 µL of IMDM supplemented with 5% FBS on day 6.

To determine total hematopoietic cell expansion, co-cultured cells were detached using 0.05% trypsin-EDTA (Gibco, Cat# 25300054), resuspended in FACS buffer, and stained with anti-CD45-PE (BioLegend, clone HI30, Cat# 304008) and DAPI. Absolute numbers of viable $CD45^{+}$ cells were determined using CountBright Absolute Counting Beads (Invitrogen, Cat# C36950) on a CytoFLEX S flow cytometer (Beckman Coulter). Hematopoietic expansion was expressed as fold change relative to the number of hematopoietic cells initially seeded. Matched experimental replicates were used to compare the hematopoietic supportive capacities of $CD271^{+}CD90^{+}$ and $CD271^{+}CD90^{-}$ MSCs.

#### Bioinformatic analysis: detailed parameters

For dimensionality reduction, the top 15 to 50 principal components were used to construct a shared nearest neighbor (SNN) graph. Clustering was performed using the FindClusters function at a resolution of 0.8, and clusters were visualized using UMAP. Cell-type annotation was performed by identifying cluster-specific markers using FindAllMarkers, cross-referencing canonical markers from the literature, and incorporating annotations provided by SingleR. Differential expression analysis between subpopulations was performed using the Wilcoxon rank-sum test implemented in Seurat.

To account for inter-donor variability, pseudobulk differential expression analysis was performed using edgeR, with raw counts aggregated per donor and CAR subpopulation and donor identity included as a covariate. The relative contributions of donor and subpopulation identity to transcriptional variation were assessed through gene-wise variance decomposition. Leave-one-donor-out sensitivity analyses were performed by sequentially excluding individual donors and assessing the concordance of differential expression profiles with those obtained from the full cohort using Spearman correlation.

Functional characterization of stromal subpopulations was performed using Gene Ontology (GO) enrichment and gene set enrichment analysis (GSEA). Gene regulatory networks were inferred using SCENIC, combining transcription factor–target gene co-expression with cis-regulatory motif enrichment. Regulon activities were quantified using

AUCell and compared across stromal subpopulations. Where applicable, P values were adjusted for multiple testing using the Benjamini–Hochberg procedure.

CellChat was used to infer putative intercellular communication networks within the Seurat-processed data using its curated ligand–receptor interaction database. Pathway-specific communication probabilities and incoming and outgoing signaling strengths were computed and visualized using the netVisual_circle and netAnalysis_signalingRole_heatmap functions.

RNA velocity vectors were calculated using the dynamical model in scVelo and projected onto the UMAP embedding generated in Seurat. Partition-based graph abstraction (PAGA) and latent time estimates were used to infer putative differentiation relationships between stromal subpopulations.

For cross-dataset integration, raw count matrices from four published BM-MSC datasets were reprocessed using a standardized preprocessing workflow that accounted for differences in intronic read inclusion across Cell Ranger versions. Integration was performed using CONCORD with default parameters optimized for imbalanced datasets. Correspondence between stromal populations was assessed through original cell-type annotations, transcriptional signature scores, marker expression, and area under the receiver operating characteristic curve (AUC) analysis.

For culture-expanded MSCs, native stromal transcriptional signatures and GSEA were used to assess the preservation of population-associated molecular programs following in vitro expansion. Transcriptional identity retention was further quantified using a 30-nearest-neighbor approach, correcting the proportion of neighboring cells of the same sorted origin for their relative abundance in the dataset.

Detailed computational workflows, software versions, analysis parameters, and scripts will be provided in an accompanying GitHub repository.

#### Statistical analysis

Statistical analyses of experimental data were performed using GraphPad Prism, whereas transcriptomic and computational analyses were performed using the R and Python packages described above.

For experimental assays, robust regression and outlier removal (ROUT) was used where applicable [specify Q threshold and analyses subjected to outlier removal]. Paired statistical tests were used for matched experimental replicates. Comparisons involving multiple experimental groups were performed using ANOVA with appropriate multiple-comparison procedures. Comparisons of semi-quantitative CD90 scores between clinical outcome groups were performed using two-sided Mann–Whitney U tests.

For donor-level transcriptomic analyses, individual donors were considered biological replicates. Multiple-testing correction was performed using the Benjamini–Hochberg procedure where applicable.

Details of statistical tests, sample sizes, measures of variability, and significance thresholds are provided in the corresponding figure legends. Experimental data are presented as mean $\pm$ standard error of the mean (SEM) unless otherwise indicated. $P < 0.05$ or $FDR < 0.05$ was considered statistically significant, as appropriate.
